# Driving Phenylalanine-to-Tyrosine Misincorporation Generates Neoantigens and Enhances Anti-Tumor Immunity

**DOI:** 10.64898/2026.11.30.770249

**Authors:** Veronica Costiniti, Megan Korn, Wyatt C. Tran, Nandhini Rajesh Babu, Albert Sohn, Ioana Clotea, Minkyung Kim, Mark Yarmarkovich, Beatrix Ueberheide, Douglas Biancur, Robert S. Banh

## Abstract

Neoantigen-based cancer immunotherapy is a promising approach that enables highly specific targeting of cancer cells through different biological tools and minimizing damage to healthy tissues. Despite this advantage, neoantigen therapies face significant challenges which can limit tumor immunogenicity, such as tumor heterogeneity, variable mutation rates, and immune evasion through loss or downregulation of antigen presentation. Pancreatic ductal adenocarcinoma (PDAC) is considered one of the most resistant tumors to immunotherapy in part due to its relatively low mutational burden, which results in poor neoantigen presentation and weak immune responses. However, several studies have demonstrated that PDAC patients with higher immunogenicity exhibit improved survival. In this work we show that systemic neoantigen production can be induced in PDAC and other cancers by leveraging the tumor microenvironment, specifically by tuning amino acid availability. By engineering new tools to monitor and target phenylalanine-to-tyrosine (FtY) substitutions *in vitro* and *in vivo*, we demonstrate that FtY mistranslational errors in PDAC can be modulated by altering the balance between phenylalanine (Phe) and tyrosine (Tyr). We demonstrated that FtY misincorporation reshapes the cancer cell proteome, generating new classes of targetable FtY neoantigens, including cell surface proteins (e.g. MHC) or immunopeptides. To induce FtY errors in PDAC tumors, mice were treated with nitisinone (an FDA approved HPD inhibitor) to increase Tyr levels. We found that Tyr elevation *in vivo* combined with immune checkpoint blockade (ICB), reduces tumor burden by enhanced T-cell cytotoxicity. Our findings reveal an anti-tumor therapeutic strategy that turns the translational error of FtY misincorporation into a targeted vulnerability.

## INTRODUCTION

Cancer immunotherapy stands as a powerful clinical therapy with increasing drug approvals and preclinical development. One of the main strategies relies on harnessing neoantigens, foreign proteins absent in normal tissues, which specifically emerge in tumors through mechanisms like genomic mutations, aberrant transcriptomic variants, post-translational modifications (PTMs), and viral open reading frames (ORFs)^1,2^. Neoantigens are highly immunogenic tumor specific peptides that are strongly recognized by T-cells. Inside cancer cells, neoantigen proteins undergo proteasomal degradation into 8 to 12-mer peptides, which are transported to the endoplasmic reticulum, loaded onto major histocompatibility complex (MHC) proteins, and displayed on the cell surface as non-self epitopes. There, they engage T-cell receptors to trigger activation and cytotoxic tumor killing^3^.

Cancer immunotherapy, including immune checkpoint blockade (ICB), personalized tumor vaccines, and adoptive T cell transfer (e.g., CAR-T cells), enhance antitumor immunity by increasing T-cell activity and promoting tumor elimination^1^. Yet challenges persist, as the neoantigens presented to T-cells vary widely in sequence and production rates across individuals and tumor types. Additionally, immunotherapy is not usually effective against solid tumors, such as PDAC, because of their low mutational burden^4–6^. However, there is evidence that increased production of unique high-quality neoantigens helps to target PDAC through immunotherapy in patients^7–10^.

Emerging results suggest that mRNA translational errors (a.k.a. mistranslation) during protein synthesis contribute to neoantigen generation, potentially offering new avenues to overcome these limitations. Translation of mRNA into a polypeptide requires multiple steps, including the efficient charging of tRNAs, correct selection of the specific amino acid, and faithful decoding of mRNA by the ribosome. Although proofreading mechanisms monitor and correct errors throughout mRNA translation, mistakes can still occur at various points. An error that successfully evades these proofreading mechanisms to incorporate an amino acid that is different than what is encoded by the mRNA is called mistranslation. Mistranslation of different amino acids has been reported and identified in yeast and bacteria^11^. In mammals, evidence for codon reassignment was proven for leucine- and alanine-to-serine in mouse xenograft models^12^, methionine-to-cysteine in rat liver^13–15^, tryptophan-to-phenylalanine^16^ as well as arginine-to-cysteine substitutions in different human cancer cell lines^17^. Mistranslation leads to either negative or positive consequences, by producing misfolded and/or dysfunctional proteins, and/or by contributing to the evolution of a new proteome^18,19^. There are several conditions that can lead to mistranslation, such as mistranscription, misacylation of tRNAs due to defects in aminoacyl-tRNA synthetases, faulty tRNA modifications, and decoding errors occurring during translation^19,20^. The tumor microenvironment, such as PDAC model, is characterized by physical pressure, oxidative stress, hypoxia, defective immune surveillance, low mutational burden, and nutrient deprivation^4,5,21–27^. This nutrient limitation triggers transcriptional and translational reprogramming events^8^, potentially increasing the likelihood of translational errors.

In this work, we sought to assess mistranslation occurrence in PDAC *in vitro* and *in vivo* by focusing on phenylalanine (Phe, F) to tyrosine (Tyr, Y) misincorporation (FtY). The high degree of structural, codon, and anti-codon similarity between F and Y heightens the possibility of mistranslation occurrence. Additionally, the physicochemical properties of Tyr (e.g. hydrogen bonding, van der Waals forces, and π-stacking) make it one of the most effective amino acids for mediating molecular recognition, particularly in immunotherapy^28^. Therefore, we engineered new molecular tools to detect and measure FtY *in vitro* and *in vivo*. We found that high Tyr:Phe ratios greatly increased FtY errors specifically in cancer cells *in vitro*. Furthermore, we were able to induce FtY errors in PDAC tumors by increasing Tyr availability in mice with nitisinone (NTBC), an FDA approved drug which inhibits 4-hydroxyphenylpyruvate dioxygenase (HPD) activity, which catalyzes the second key step in the breakdown of tyrosine. NTBC administration *in vivo* led to sufficient Tyr:Phe imbalance in the tumoral tissue to cause FtY misincorporation, generated a new class of FtY neoantigens, and decreased tumor burden by triggering the T-cells immune response. Based on these findings, we combined NTBC administration with immune checkpoint blockade therapy (anti-PD-1) and found that this strategy effectively reduced tumor burden. Additionally, FtY induced neoantigens are detectable and can be targeted by biologics, such as engineered antibodies, representing a novel vulnerability that can be leveraged for anti-tumor therapy. Collectively, our findings establish that intentionally inducing FtY mistranslation in PDAC opens new avenues for the development of targeted immunotherapies in cancers.

## RESULTS

### High Tyr:Phe imbalance increases FtY misincorporations in cancer cells

Phe-to-Tyr (FtY) mRNA translational errors have been well documented and characterized in other species, such as *Drosophila*^29^, except mammalian models. To determine whether human cancer cells can undergo FtY misincorporation, we generated a FtY reporter by mutating the critical Tyr in the fluorescent protein chromophore region to Phe, effectively preventing fluorescence to happen (e.g. EGFP Y66F, **Figures 1A-B**)^30^. We also generated mCardinal and Katushka2S YF mutant reporters (**Figure 1B**), each paired with an internal control: EGFP with IRES-mCherry, and mCardinal and Katushka2S with IRES-zsGREEN. FtY reporters are expected to fluoresce upon FtY misincorporation to allow formation of the Tyr-chromophore. Consistent with previous reports^30–32^, EGFP Y66F loses all fluorescence in PDAC cells grown in control conditions (**Figure 1C, left panel**). By contrast, we found that high Tyr in the absence of Phe induced fluorescence in the FtY reporters (**Figure 1C, right panel**), demonstrating that PDAC cells undergo FtY mRNA translational errors through the modulation of the nutrient environment. Moreover, the percentage of FtY misincorporating PDAC cells was dependent on the levels of extracellular Tyr, suggestive of higher rates of FtY misincorporation in response to the nutrient environment in PDAC cells (**Figures 1C-E**)^23,33^. As Phe is encoded by two codons (TT[T/C]), we compared FtY misincorporation using reporters that decoded each one individually. This revealed that FtY misincorporation occurred at similar levels on both Phe codons (TT[T/C]) (**Figure 1F**), ruling out a codon-dependent contribution to the observed FtY error rate. FtY misincorporation in PDAC cells in high Tyr was also affected by Phe levels in the nutrient environment, with complete suppression in the presence of 250µM Phe (**Figures 1G-H**, **Figure S1A**). This indicates that at low Phe concentrations, likely similar to plasma^34^ and tumoral microenvironments^6^, high Tyr can increase the FtY error rates during mRNA translation in PDAC cells.

**Figure 1.**
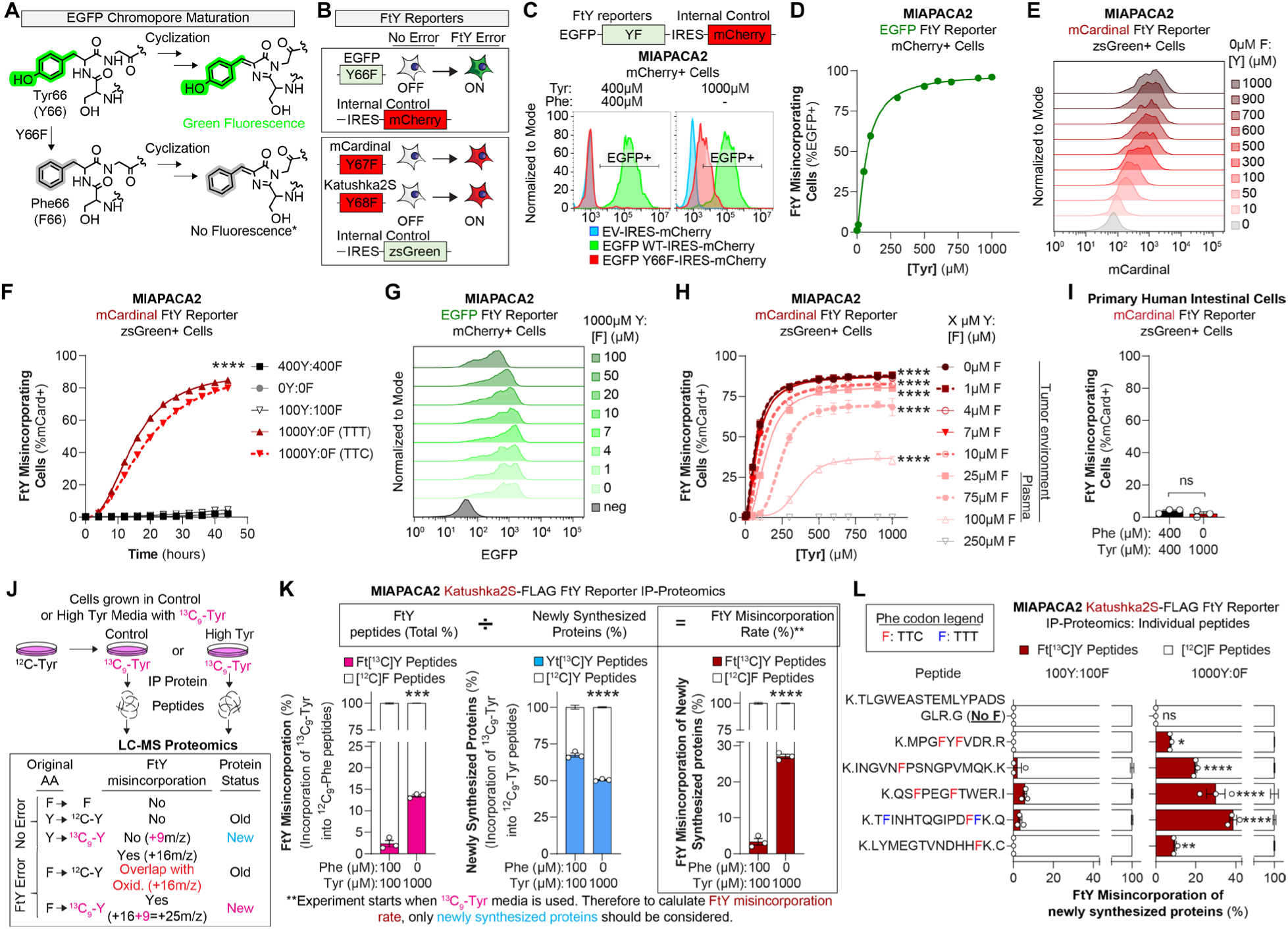
High Tyr:Phe imbalance drives Phe-to-Tyr (FtY) misincorporation. **A**, Schematic illustrating EGFP chromophore maturation and the conserved Tyr residue (Y66) essential for fluorescence which has been replaced by Phe (F66). **B**, Schematic of the FtY mutant reporters that were designed to test mistranslation *in vitro*. Each reporter was mutated at a residue on the chromophore area: EGFP Y66F, mCardinal Y67F and Katushka2S Y68F. To provide internal control, EGFP was followed by IRES-mCherry, mCardinal and Katushka2S were followed by IRES-zsGREEN. FtY reporters would fluoresce upon FtY misincorporation to allow formation of the Tyr-chromophore. **C**, Representative flow plots of EGFP-IRES-mCherry reporter in MIAPACA2 cell line, comparing the empty vector (EV), the wild-type (WT) isoform and the FtY mutant (Y66) in control (400µM:400µM) and high Tyr:Phe (1000µM:0µM) conditions. The EV-IRES-mCherry and the EGFP WT-IRES-mCherry were used to establish the fluorescence thresholds. The efficiency of each reporter was evaluated by performing three independent biological experiments (*n=3*) for each cell line used in this work. **D**, Percentage quantification of MIAPACA2 PDAC cells expressing EGFP Y66F which undergo FtY misincorporation upon increasing Tyr concentration, in absence of Phe. EGFP Y66F fluorescence was used as a marker to measure the percentage of FtY misincorporating cells, normalized to the cells positive for mCherry (*n=3*). **E**, Representative flow plots of mCardinal-IRES-zsGREEN reporter in MIAPACA2 PDAC cells upon Tyr titration in media without Phe (*n=3*). **F**, Percentage quantification of misincorporating MIAPACA2 cells expressing mCardinal Y67F-IRES-zsGREEN. The fluorescence intensity was measured over time upon control conditions (400µM:400µM), absent Y and F (0µM:0µM), high Tyr:Phe (1000µM:0µM). Constructs expressing individual Phe codons (TTT and TTC) were tested (*n=3*). **G**, Representative flow plots of FtY misincorporation in MIAPACA2 cells expressing EGFP Y66F-IRES-mCherry upon high Tyr and increasing concentration of Phe (*n=3*). **H**, Percentage quantification of MIAPACA2 cells expressing mCardinal Y67F-IRES-zsGREEN undergoing FtY misincorporation (*n=3*). Phe range concentration physiologically similar to plasma and tumor microenvironment is highlighted on the right side of the graph. **I**, Primary human intestinal cells have been infected with mCardinal Y67F-IRES-zsGREEN reporter. Mistranslation was measured by detecting cells expressing zsGREEN and positive for mCardinal in control (400µM:400µM) and high Tyr:Phe (1000µM:0µM) conditions. **J**, Schematic of ^13^C_9_-Tyr labelling of cell media to measure newly translated proteins of cells grown in control and high Tyr:Phe conditions for 72 hours. Cells are harvested for digestion, followed by LC-MS/MS proteomics. Newly synthesized peptides are labelled with ^13^C_9_-Tyr, in control conditions, while old existing peptides are not labelled. In high Tyr:Phe conditions, FtY misincorporation is detected by measuring the incorporation of ^13^C_9_-Tyr into Phe (F)-containing peptides. **K**, Quantification of incorporation of ^13^C_9_-Y into ^12^C_9_-Phe and ^12^C_9_-Tyr peptides analysed by LC-MS/MS proteomics in MIAPACA2 Katushka2S-FLAG FtY reporter cells grown in control (100µM:100µM) and high Tyr:Phe (1000µM:0µM) conditions. To increase peptide coverage, we immunopurified FLAG-Katushka2S FtY reporter for FtY analysis. The total amount of FtY peptides was calculated and then divided by the newly synthesized protein to derive the FtY misincorporation rate. Only newly synthesized proteins have been considered to deduce FtY misincorporation rate. **L**, Representation of identified peptides among newly synthesized proteins undergoing FtY misincorporation (%) in control (100µM:100µM) and high Tyr:Phe (1000µM:0µM) conditions upon ^13^C_9_-Tyr labelling. Where *“n”* represents the number of biologically independent replicates. Graphs (mean ± s.e.m.) were compared using two-way Student *t-test* (**I**) or two-way ANOVA (**F**, **H, K-L**), followed by Bonferroni’s post-hoc test (*\*\*p<0.01,* \*\*\*\**p<0.001*).

We next asked if high Tyr driven FtY misincorporation was restricted to human PDAC cells. We observed that high Tyr:Phe imbalance can trigger FtY errors at varying degrees in other human cancer types, such as neuroblastoma (SKNDZ, SKNAS, Kelly), breast (MDA-MB-231), endometrial (HEC-1-A), lung (NCI-H441) (**Figures S1B-F)**. In addition, mouse KPC (*Kras^G12D^; TP53^-/-^; p48-Cre*) PDAC cells (DB168 and HY19636) were susceptible to FtY errors when grown in high Tyr:Phe conditions (**Figure S1G**). Interestingly, non-cancerous cells, including primary human intestinal epithelial cells (HIEC) (**Figure 1I**), primary mouse cortical neurons, and primary mouse embryonic fibroblasts (MEFs), were resistant to high Tyr driven FtY misincorporation (**Figures S1H-I**). This indicates that cancer cells, but not normal cells, can increase FtY errors in response to high Tyr:Phe imbalance in the nutrient environment. This difference may reflect altered translation rates and/or a greater intrinsic propensity of the tumoral cell translational machinery to incur errors. Together, these results suggest that FtY errors potentially represent a specific feature to distinguish between cancer cells and normal ones.

To determine the FtY rate in cancer cells, we isotopically labelled PDAC cells with ^13^C_9_-Tyr to measure the misincorporation of Tyr during mRNA translation in control or high Tyr conditions by proteomics (**Figure 1J**). Newly synthesized proteins can be determined by measuring the incorporation of ^13^C_9_-Tyr into Tyr (Y)-containing peptides. FtY misincorporation is detected by measuring the incorporation of ^13^C_9_-Tyr into Phe (F)-containing peptides^20^. High reactive oxygen species have been reported to oxidize Phe to create para-, meta-, or ortho-Tyr^35^. Because FtY substitution adds an extra oxygen (+16m/z), which is like oxidation, our ^13^C_9_-Tyr labelling approach increases the likelihood of detecting true FtY misincorporated peptides (9+16 = +25m/z) from oxidated peptides (+16m/z)^36^ (**Figure 1J**). To increase peptide coverage for FtY analysis, we immunopurified Katushka2S-FLAG FtY reporter. We detected Ft[^13^C_9_-Y] in ∼10% of all F-containing peptides in high Tyr conditions. When accounting for newly synthesized peptides (Yt[^13^C_9_-Y]-labelled), we determined that the FtY error rate for all new peptides was ∼25% in high Tyr conditions (**Figure 1K**). In addition, we found that high Tyr induced FtY substitutions in both Phe codons (TT[T/C]) and at all positions in all newly synthesized F-containing peptides at an error rate of 10-40% (**Figure 1L**) and that only high Tyr:Phe, rather than deprivation of other amino acids, drives FtY substitutions (**Figure S1J).** Our data demonstrates that upon high Tyr:Phe imbalances, Tyr is directly misincorporated at Phe codons during the synthesis of newly translated proteins in cancer cells.

### Decoding errors drive FtY misincorporation in cancer cells but not tRNA^Phe^ mischarging

Studies have demonstrated that tRNA mischarging can contribute to mRNA translational errors^11,37^, such as tryptophan-to-phenylalanine (WtF) substitutions in human cancer cells^16^. tRNA^Phe^ is aminoacylated (a.k.a. charged) with Phe by the Phe-tRNA synthetase (FARS) heterodimers, FARSA and FARSB^38–40^. FARSA catalyzes the aminoacylation of Phe to tRNA^Phe^, while FARSB plays a critical role in proofreading and editing of mischarged tRNA^Phe^. FARSB editing mutants exhibited increased FtY misincorporation in *Drosophila*, presumably by mischarging tRNA^Phe^ with Tyr^29^. To assess whether high Tyr:Phe imbalance mischarged tRNA^Phe^ with Tyr in our model, we pulled down tRNA^Phe^ using a biotinylated oligo, deacylated the tRNA, and measured charging by liquid chromatography-mass spectrometry (LC-MS) (**Figure S2A**) from cells grown in control or high Tyr conditions. It should be noted that the levels of tRNA^Phe^ or tRNA^Tyr^ were not affected by high Tyr (**Figure S2B**). As expected, we detected deacylated Phe from tRNA^Phe^ pulldown in control conditions and significantly less in high Tyr conditions (**Figure S2B**). However, Tyr was not detected using tRNA^Phe^ pulldown in high Tyr conditions (**Figure S2B**). This indicates that FtY driven by high Tyr:Phe imbalance in mammalian cancer cells is not caused by Tyr mischarging of tRNA^Phe^.

Next, we investigated the role of ribosomal decoding errors in inducing FtY misincorporation. Several ribosomal decoding errors arise from mismatches between the bases of the tRNA anticodon and the codon during mRNA translation, leading to substitutions such as arginine (CG[C/U])-to-cysteine (UG[C/U]) (RtC)^17^. Through the tRNA wobble effect, tRNA^Phe(GAA)^ can decode both Phe (UU[U/C]) codons, and tRNA^Tyr(GUA)^ can decode both Tyr (UA[U/C]) codons. Of note, the anti-codon of the tRNA^Tyr(GUA)^ is pseudouridylated (Ψ35) to improve stability and enhance base pairing during mRNA translation^41–43^. Phe and Tyr codons are similar, but differ in the 2^nd^ base of the codons (**Figure 2A**). mRNA decoding errors of Phe codons with tRNA^Tyr(GUA)^ would require U-U or U-Ψ base pairing to occur during translation (**Figure 2B**). In fact, these interactions follows a clear hierarchy, with U-U being the least stable, Ψ-U providing moderate enhancement, and Ψ-Ψ offering the highest strength due to its maximized hydrogen bonding and base stacking^43,44^. As pseudouridine offers additional opportunities of hydrogen bonding (**Figure 2B**)^44,45^, we predicted that pseudouridylation can increase FtY misincorporation in cancer cells. In order to test this, we measured FtY misincorporation in cancer cells transfected with *in vitro* transcribed (*IVT*) U-, 5-methoxyU- (5moU), Ψ-, or N1-methyl Ψ (m1Ψ)-modified mRNA of mCardinal reporter (**Figure 2C**). Transfection with wild-type (WT) mCardinal mRNA allowed cancer cells to become fluorescent in control and high Tyr conditions, indicating successful translation of all *IVT* mRNA (**Figures 2D-E**). Consistent with endogenous expression, *IVT* mCardinal YF mRNA transfection induced fluorescence only in high Tyr:Phe conditions and did not fluoresce in control conditions (**Figures 2D-E**). This also demonstrates that FtY misincorporation is not caused by mutational changes or transcriptional errors of the FtY reporter mRNA. Interestingly, cancer cells transfected with Ψ-modified mRNAs had higher FtY misincorporation than unmodified U-mRNAs, such as U and 5moU (**Figures 2D-E**). This indicates that Ψ base pairing provides more opportunities for tRNA^Tyr(GUA)^ to decode Phe codons, UU[C/U].

**Figure 2.**
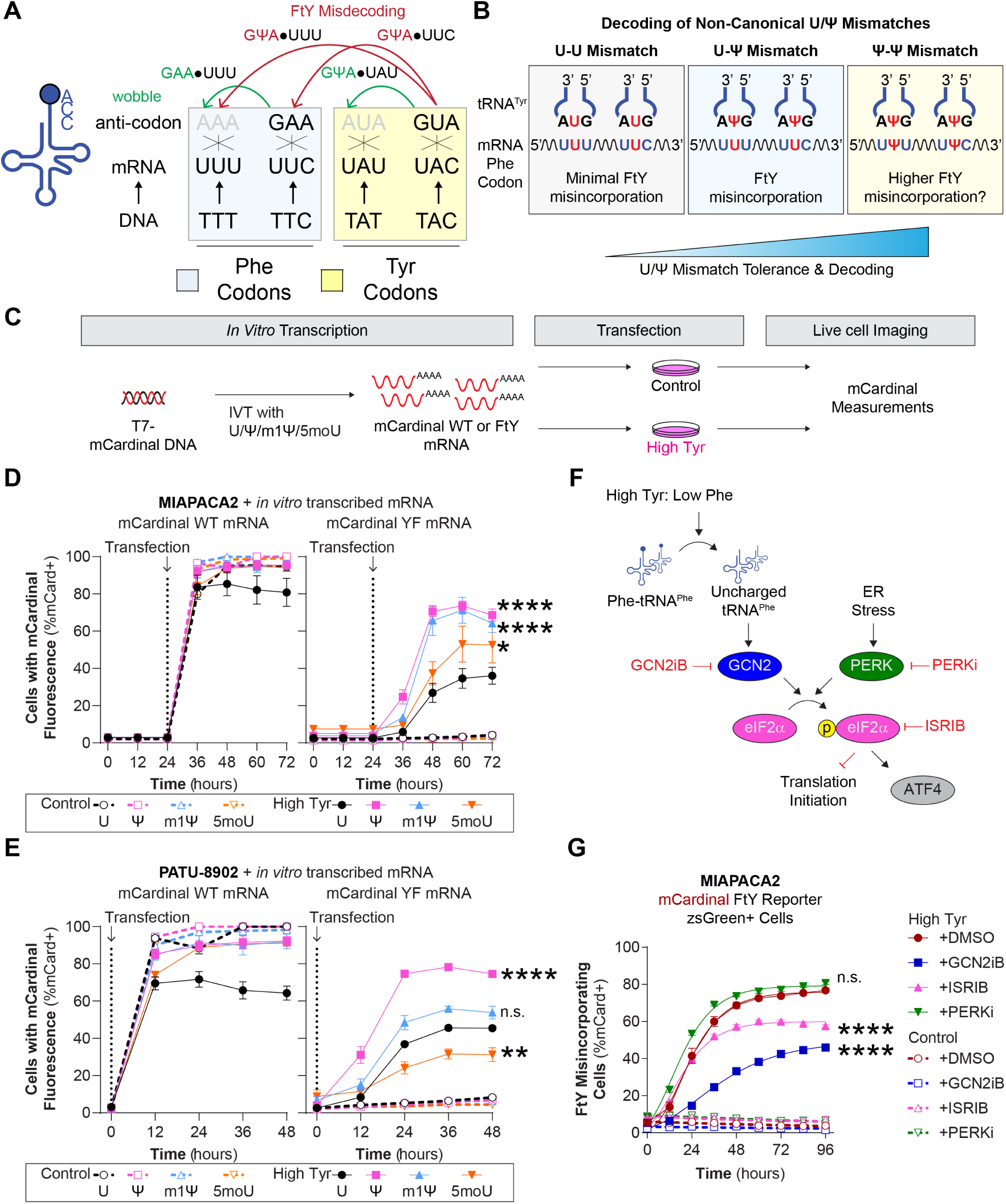
FtY misincorporation is driven by misdecoding of tRNA^Tyr^ on Phe codons. **A**, Schematic of the tRNA wobble effect (green) which enables a single tRNA to decode for more than one codon for both tRNA^Phe(GAA)^ and tRNA^Tyr(GUA)^. The FtY misdecoding, which enables tRNA^Tyr(GUA)^ to replace tRNA^Phe(GAA)^, is highlighted by the red arrows. **B**, Representation of U-U, U-Ψ, and Ψ-Ψ mismatches during mRNA decoding of Phe codons by tRNA^Tyr(GΨA)^, highlighting how Ψ may enhance decoding efficiency and promote FtY mistranslation. **C**, Schematic of *in vitro* transcription experiment to assess RNA modifications effect on FtY mistranslation. U-, 5-methoxyU-(5moU), Ψ-, N1-methyl Ψ (m1Ψ)-modifications were tested (U/Ψ/m1Ψ/5moU). **D**, MIAPACA2 cells were transfected with *in vitro* transcribed (*IVT*) U-, 5-methoxyU-(5moU), Ψ-, N1-methyl Ψ (m1Ψ)-modified mRNA of mCardinal, WT and Y67F-IRES-zsGREEN FtY respectively. mCardinal fluorescent positive cells were quantified over time up to 72 hours to assess the misincorporation rate of mCardinal Y67F-IRES-zsGREEN in control and high Tyr conditions (*n=3*). **E**, PATU-8902 cells were transfected with *in vitro* transcribed (*IVT*) U-, 5-methoxyU-(5moU), Ψ-, N1-methyl Ψ (m1Ψ)-modified mRNA of mCardinal, WT and Y67F-IRES-zsGREEN FtY respectively. mCardinal fluorescent positive cells were quantified over time up to 72 hours to assess the misincorporation rate of mCardinal Y67F-IRES-zsGREEN in control and high Tyr conditions (*n=3*). **F**, Schematic of the signaling pathways (GCN2 and PERK) affected from high Tyr:low Phe conditions which cause amino acids imbalance and promote FtY mistranslation. **G,** Percentage quantification of MIAPACA2 PDAC cells expressing mCardinal Y67F-IRES-zsGREEN undergoing FtY misincorporation upon high Tyr overtime, in the absence and presence of specific inhibitors of GCN2 (GCN2iB), ISRI (ISRIB) and PERK (PERKi) (*n=3*). Where *“n”* represents the number of biologically independent replicates. Graphs (mean ± s.e.m.) were compared using two-way ANOVA (**D-E**, **G**), followed by Bonferroni’s post-hoc test (*\*p<0.01, **p<0.01,* \*\*\*\**p<0.001*).

Because high Tyr:Phe imbalance may activate several integrated stress response kinases (ISRKs) related to unfolded protein (PERK: Protein kinase RNA-like endoplasmic reticulum kinase) and uncharged tRNAs (GCN2: General Control Nonderepressible 2), we investigated their contribution to driving FtY errors. PERK and GCN2 phosphorylate eIF2α (p-eIF2α) to downregulate translation initiation in response to stress (**Figure 2F**). Inhibition of PERK or p-eIF2α did not affect the initial rates of high Tyr-driven FtY misincorporation in cancer cells (**Figure 2G**). By contrast, GCN2 inhibition significantly reduced FtY misincorporation in cancer cells grown under high Tyr:Phe conditions (**Figure 2G**), indicating that GCN2 activation in response to Tyr:Phe imbalance regulates FtY.

### High Tyr:Phe imbalance suppresses PDAC tumor growth in a T-cell dependent manner

PDAC tumors are characterized by a complex microenvironment consisting of severe nutrient deprivation, desmoplastic stroma, and present low immunogenic tumor neoantigens^4,6,23^. We showed that in conditions of low Phe concentrations (likely similar to plasma^34^ and tumor microenvironment^6^), FtY mistranslation can be driven *in vitro* by increasing Tyr (**Figure 1H**). Therefore, we asked whether increasing plasma Tyr level would cause a high Tyr:Phe imbalance to promote FtY errors in PDAC tumors. We treated mice with nitisinone (NTBC), a HPD (4-hydroxyphenylpyruvate dioxygenase) inhibitor, to block Tyr catabolism in the liver thereby systemically increasing plasma Tyr availability (**Figures 3A-B, Figure S3A**)^46^. NTBC treatment increased plasma Tyr concentrations from ∼60µM to 800µM and did not affect plasma Phe levels (**Figure 3C**). Interestingly, Tyr:Phe ratios also increased in orthotopic KPC (*Kras^G12D^; TP53^-/-^; p48-Cre*) PDAC tumors from mice treated with NTBC (**Figure 3D, Figure S3B**), thereby meeting the requirements of promoting FtY errors in cancer cells. To assess if the increased Tyr:Phe ratio in the tumor would promote FtY mistranslation, we then established orthotopic and subcutaneous PDAC tumors with mouse KPC cells expressing FtY reporters into the pancreata of athymic nude mice treated with or without NTBC. We detected significantly more FtY misincorporating mouse PDAC cells from orthotopic and subcutaneous tumors from athymic nude mice treated with NTBC (**Figures 3E-F** and **Figure S3C**). Furthermore, NTBC driven FtY misincorporation in mouse PDAC cells was found to be heterogeneously distributed across the tumor (**Figure 3E**). FtY event likely varies across different tumor regions, consistently with our observation that FtY misincorporation requires not only elevated Tyr but also reduced Phe availability (**Figures 1G-H** and **Figure S3B**). This demonstrates that FtY misincorporation can be induced in PDAC cancer cells *in vivo* by increasing the availability of plasma Tyr to cause a high Tyr:Phe imbalance in the tumor.

**Figure 3.**
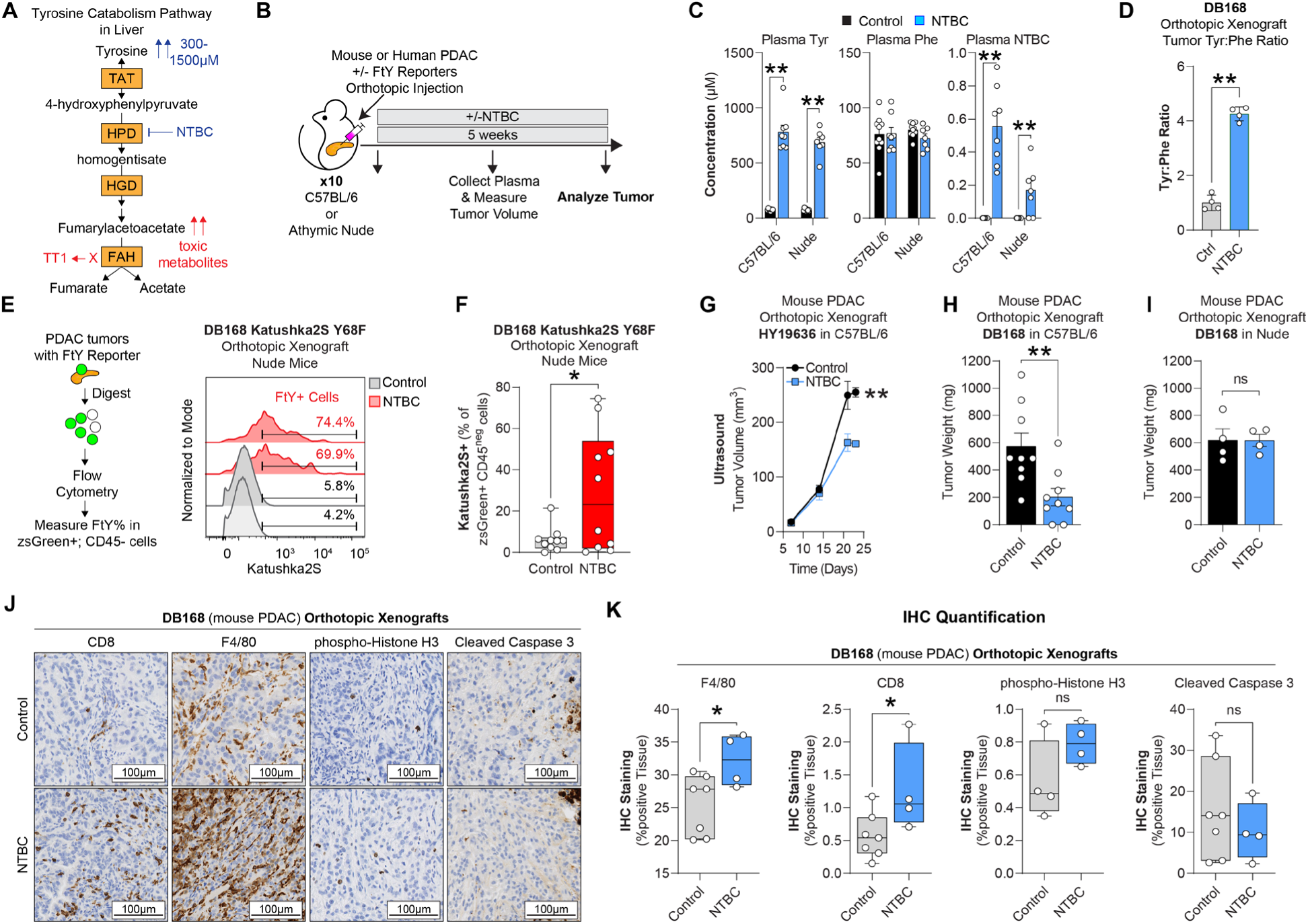
Increasing Tyr availability promotes FtY errors in PDAC tumors. **A**, Illustration of the canonical tyrosine catabolism pathway in mammalian liver. In Tyrosinemia Type I (TT1), biallelic mutations in FAH (fumarylacetoacetate hydrolase) lead to accumulation of toxic metabolites. Nitisinone (NTBC), a HPD (4-hydroxyphenylpyruvate dioxygenase) inhibitor, prevents toxic metabolite buildup, but elevates plasma Tyr levels if patients do not adhere to a Phe/Tyr-restricted diet. **B**, Schematic representing C57BL/6 or athymic nude mice orthotopically injected with human or mouse PDAC cells expressing the FtY reporters. Mice were administered nitisinone (NTBC) to block Tyr catabolism and to systemically increase plasma Tyr availability in the tumor. **C**, Metabolomic analysis of plasma collected from mice orthotopically injected with PDAC cells and treated with or without NTBC. Quantifications show Tyr, Phe and NTBC concentrations (*n=8-10*). **D**, Metabolomic analysis of the Tyr:Phe ratio in tumors collected from orthotopic xenografts (DB168 mouse cells) in athymic nude mice treated with or without NTBC (*n=4*). **E**, Schematic of orthotopic xenograft tumors expressing the FtY reporter, followed by tumor digestion for flow cytometric analysis to quantify FtY-misincorporating cells. Flowplot example of flow cytometer analysis of DB168 Katushka2S Y68F-IRES-zsGREEN digested orthotopic xenografts collected from athymic nude mice treated with or without NTBC (*n=3*). **F**, Representative flow-plot quantification of misincorporating DB168 cells expressing Katushka2S Y68F-IRES-zsGreen. Orthotopic xenografts were collected from athymic nude mice treated with or without NTBC and digested for flow cytometry analysis. Positive cells for CD45 (marker for immune cells) were excluded and zsGREEN was used as positive control (data from E) (*n=10*). **G,** Ultrasound analysis of the tumor volume (mm^3^) observed overtime in PDAC orthotopic xenograft HY19636 C57BL/6 mice, treated with or without NTBC (*n=4-5*). **H,** Histogram of tumor weight (mg) analysis of PDAC orthotopic xenograft DB168 C57BL/6 mice, treated with or without NTBC (*n=4-9*). **I,** Histogram of tumor weight (mg) analysis of PDAC orthotopic xenograft DB168 athymic nude mice, treated with or without NTBC (*n=4-9*). **J**, Representative brightfield images of tumoral section from PDAC orthotopic xenograft DB168 C57BL/6 mice treated and untreated with NTBC. Immunohistochemistry assessment of CD8 (marker for T-cells), F4/80 (marker for macrophages), phospho-histone H3 (marker for proliferating cells), cleaved caspase 3 (marker for apoptotic cells) (*n=4-7*). **K**, Quantification of brightfield images of tumoral section from PDAC orthotopic xenograft DB168 C57BL/6 mice treated and untreated with NTBC. The following markers were quantified: CD8 (marker for T-cells), F4/80 (marker for macrophages), phospho-histone H3 (marker for proliferating cells), cleaved caspase 3 (marker for apoptotic cells) (*n=4-7*). Where *“n”* represents the number of biologically independent replicates. Graphs (mean ± s.e.m.) were compared by two-way Student *t-test* (**C-F**, **H-I**, **K**) or two-way ANOVA (**G**), followed by Bonferroni’s post-hoc test (*\*p<0.01, **p<0.01*).

To investigate the effects of high Tyr on PDAC tumorigenesis, we evaluated the tumor burden of mouse KPC PDAC cells grown in the pancreata of syngeneic C57BL/6 or T-cell deficient athymic nude mice (**Figures 3G-I**). Unexpectedly, we found that NTBC treatment decreased PDAC KPC tumor burden in immune-competent C57BL/6 mice (**Figures 3G-H**). In contrast with C57BL/6 mice, NTBC treatment did not affect PDAC tumor burden in T-cell deficient athymic nude mice (**Figure 3I** and **Figure S3D**). This indicates that the anti-tumor effects of NTBC treatment were occurring in a T-cell dependent manner. NTBC treatment was found to have increased CD8^+^

T-cell and F4/80^+^ macrophages in PDAC tumors grown in C57BL/6 (**Figures 3J-K**). Taken together, these observations argue against direct anti-tumor effects of NTBC on PDAC cancer cells alone. Instead, it suggests that systemic effects of NTBC or high Tyr are necessary for the immune-dependent anti-tumor effects, potentially by inducing the formation of FtY neoantigens in PDAC tumor cells.

### High Tyr:Phe imbalance can promote FtY errors on the cell surface proteome

To investigate why NTBC treatment reduced PDAC tumor burden in a T-cell dependent manner, we assessed if high Tyr:Phe imbalances can alter the PDAC cell surface proteome. Cell surface proteins were isolated from human and mouse PDAC cells cultured in control or high Tyr:Phe media containing ^13^C_9_-Tyr using biotinylation followed by streptavidin enrichment (**Figure 4A**). Although both human (MIAPACA2) and mouse (DB168) PDAC cells showed a differential protein level upon high Tyr treatment (**Figure 4B**), these changes were independent of FtY misincorporation events (**Figure 4C** and **Figure S4A**). Indeed, while there were several significant changes in surface protein composition, Gene Ontology analysis confirmed that the cell surface pulldown remained enriched for proteins associated with the cell surface in both conditions (**Figure S4B**). Closer examination of extracellular plasma membrane proteins revealed that FtY errors were significantly higher in cancer cells grown under high Tyr conditions (**Figures 4D-E** and **Figures S4C-D**). In addition, we detected FtY errors in intracellular proteins that were associated with surface protein pulldown from cells grown in high Tyr conditions (**Figures 4F-G** and **Figure S4E-F**). These results indicate that FtY misincorporation can occur in newly synthesized proteins, which can also be trafficked to the cell surface of cancer cells (**Figure 4H**).

**Figure 4.**
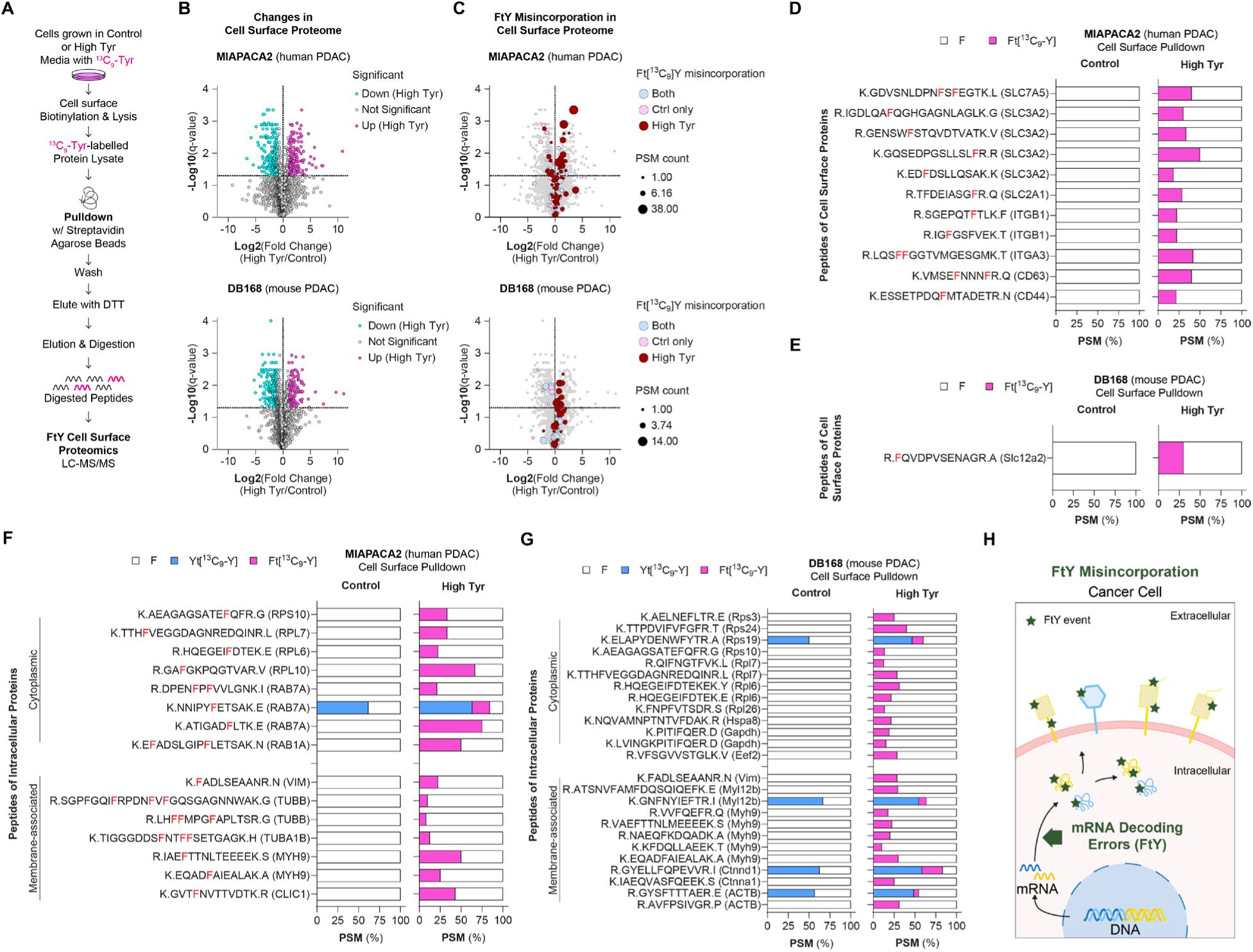
High Tyr:Phe imbalance can promote FtY errors on the cell surface proteome. **A**, Illustration of the protocol for cell surface biotinylation and lysis of cells grown in control or high Tyr media ^13^C_9_-Tyr. Eluted peptides were analyzed through liquid chromatography tandem mass spectrometry (LC-MS/MS). ^13^C_9_-Tyr labelled peptides are highlighted in pink. **B**, Volcano plot representation of the cell surface proteomic analysis of MIAPACA2 human and DB168 mouse PDAC cells. Significant downregulated and upregulated proteins are highlighted by the corresponding color. **C**, Volcano plot representation of the FtY misincorporation occurrence in cell surface proteomic analysis of MIAPACA2 human and DB168 mouse PDAC cells. PSM count, tallying ^13^C_9_-Tyr containing peptide spectra, and significant differences are highlighted by dot size and colors. **D**, Representative peptides list of the cell surface proteomic analysis of MIAPACA2 human PDAC cells. Control and high Tyr conditions were compared to identify the main mistranslating peptides Ft[^13^C_9_-Y]. Mistranslating residues for each peptide are highlighted in red. The plot represents the spectral count percentage (PSM%). **E**, Representative peptide of the cell surface proteomic analysis of DB168 mouse PDAC cells. Control and high Tyr conditions were compared to identify the main mistranslating peptides Ft[^13^C_9_-Y]. Mistranslating residues for each peptide are highlighted in red. The plot represents the spectral count percentage (PSM%). **F**, Representative list of the cell surface proteomic analysis of cytoplasmic and membrane-associated peptides in MIAPACA2 human PDAC cells. Control and high Tyr conditions were compared to identify new synthesized proteins Yt[^13^C_9_-Y] and mistranslating peptides Ft[^13^C_9_-Y]. Mistranslating residues for each peptide are highlighted in red. The plot represents the spectral count percentage (PSM%). **G**, Representative list of the cell surface proteomic analysis of cytoplasmic and membrane-associated peptides in DB168 mouse PDAC cells. Control and high Tyr conditions were compared to identify new synthesized proteins Yt[^13^C_9_-Y] and mistranslating peptides Ft[^13^C_9_-Y]. Mistranslating residues for each peptide are highlighted in red. The plot represents the spectral count percentage (PSM%). **H,** Schematic illustration of FtY misincorporation of cell surface proteins. Volcano plots were compared by Welch’s *t-test* with Benjamini–Hochberg multiple hypothesis testing correction to calculate q-values.

### FtY misincorporation generates neoantigens and alters the immunopeptidome

Because FtY misincorporation occurs throughout the proteome, we hypothesized that peptides derived from FtY-modified proteins may be presented on the cell surface by major histocompatibility complex class I (MHC-I) molecules (**Figure 5A**). In addition, the MHC-I molecules may themselves be either wild-type or FtY-misincorporated (**Figure 5B**)^47–49^. Therefore, we assessed FtY misincorporation on MHC-I and the immunopeptidome by proteomics^50^ in human leukocyte antigen (HLA) class I molecule HLA-A*24:02 superfamily^48,51,52^ expressing cancer cell line, grown in control or high Tyr media containing ^13^C_9_-Tyr (**Figure S5A** and **Figure 5C**). Consistent with our earlier surface proteome FtY results (**Figures 4D-G**), we only detected FtY misincorporation across the MHC-I HLA-A*24:02 in high Tyr conditions (**Figure 5C**). FtY misincorporation occurred in 20% of each Phe position in Phe-containing peptide from HLA-A*24:02 (**Figure 5C**). Because amino acids lining the MHC-I peptide-binding groove influence which immunopeptides can bind and be presented, these findings suggest that FtY misincorporation may alter MHC-I peptide-binding preferences and present new antigens.

**Figure 5.**
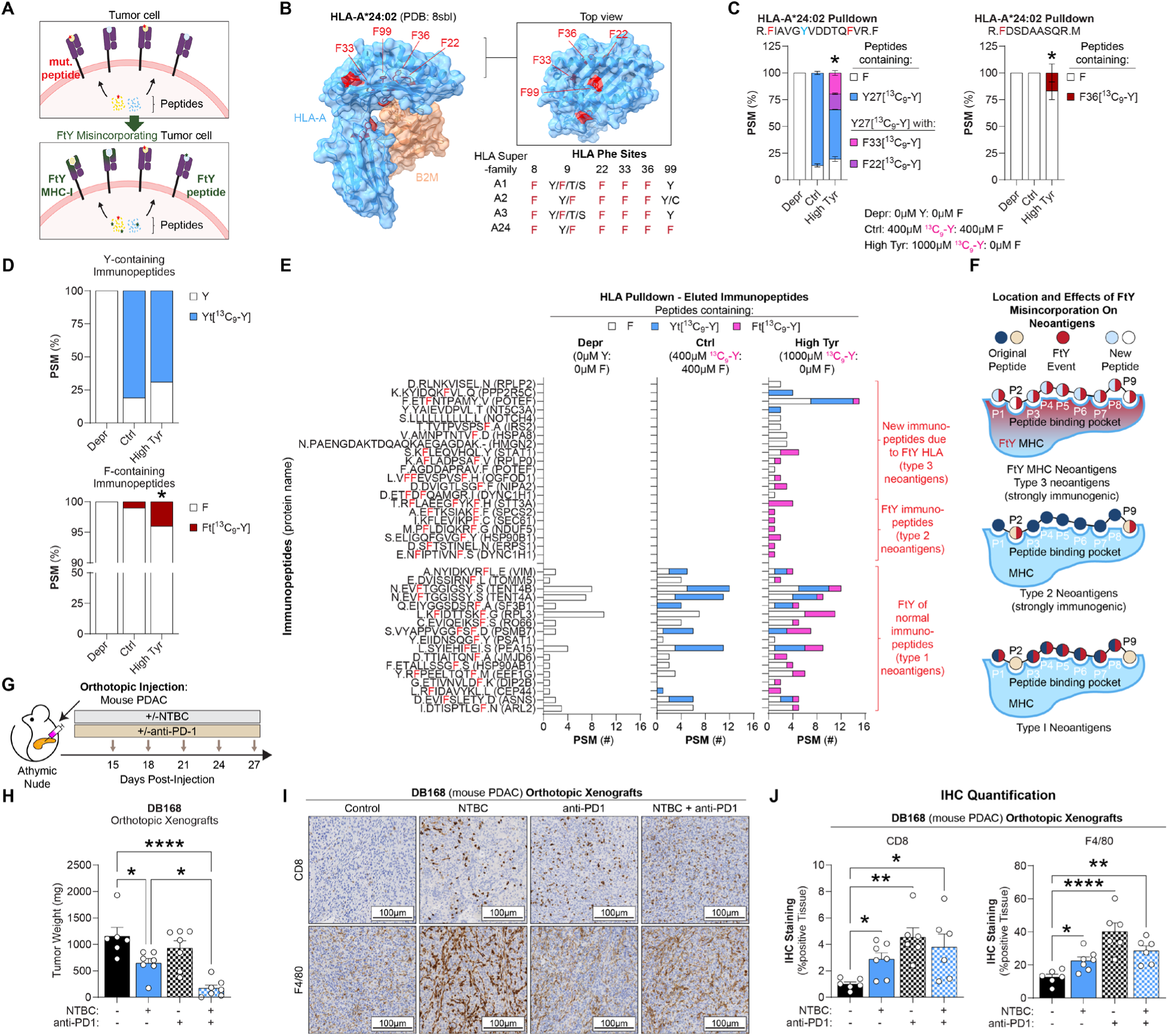
FtY increases neoantigen presentation and sensitivity to immunotherapy. **A**, Schematic illustration of immunopeptide presentation on major histocompatibility complex I (MHC-I) on tumor cells undergoing or not FtY misincorporation. FtY-misincorporated immunopeptides are identified by dark green stars, and mistranslating MHC-I are highlighted in dark green. Red stars represent peptides arising from genetic mutations. **B**, Side-view and top-view structures of MHC-I (HLA-A*24:02), Phe residues are highlighted in red. A table summarizes the corresponding amino acid residues at these Phe-equivalent positions across the HLA superfamily. PDB: 8sbl. **C**, Fractional PSM of unlabeled, Yt[^13^C_9_-Y], and Ft[^13^C_9_-Y] for the indicated HLA-A*24:02 peptides from MHC-I pulldowns from SKNAS cells grown in control (Ctrl, Y:F=400µM:400µM), deprived (Depr, Y:F=0µM:0µM), or high Tyr media (Y:F=1000µM:0µM) for 72 hours. The quantification portrays the % of peptide from MHC-I that undergoes labelling in all three media on the interested F and Y residues (*n=3*). **D**, Fractional PSM labeling of immunopeptides eluted from immunopurified HLA-A*24:02 from SKNAS cells grown in deprived (Depr, Y:F=0µM:0µM), control (Ctrl, Y:F=400µM:400µM) and high Tyr (Y:F=1000µM:0µM) media containing ^13^C_9_-Y for 72 hours. **E**, Fractional labeling and PSM counts of representative immunopeptides eluted from immunopurified HLA-A*24:02 complexes from SKNAS cells cultured for 72 hours in deprived (Depr, Y:F=0µM:0µM), control (Ctrl, Y:F=400µM:400µM) and high Tyr (Y:F=1000µM:0µM) media supplemented with ^13^C_9_-Y. Sequences have been aligned highlighting the F undergoing mistranslation in red. The immunopeptides have been divided into 3 classes. Immunopeptides are grouped into type 1 or 2 neoantigens. Class 3 includes new type of neoantigens in cancer cells grown in high Tyr, undergoing or not FtY mistranslation, which are recognized and presented by mistranslating MHC-I binding pockets. **F**, Illustration of the MHC-I peptide-binding pocket showing FtY misincorporated MHC-I binding pockets residues and immunopeptides. Neoantigens are divided into three types, (from top to bottom type 3, 2 and 1. **G**, Schematic of the *in vivo* experiment with athymic nude mice harboring syngeneic PDAC subcutaneous xenograft, treated with or without NTBC. Animals were periodically (every three days) injected with Fc-blocked (L234A L235A P329G (LALAPG)), IgG2c control or anti-PD-1 antibodies. **H,** Tumor burden quantification (mg) of tumors extracted from orthotopic PDAC xenografts DB168 C57BL/6 mice treated with or without NTBC and/or anti-PD-1 injection (*n=6-7*). **I**, Representative brightfield images of tumoral section from PDAC orthotopic xenograft DB168 C57BL/6 mice treated and untreated with NTBC and anti-PD-1. The following markers were stained through histochemistry: CD8 (marker for T-cells), F4/80 (marker for macrophages). Scale bars are shown (*n=6-7*). **J**, Quantification of brightfield images of tumoral section from PDAC orthotopic xenograft DB168 C57BL/6 mice treated and untreated with NTBC and anti-PD-1. The following markers were quantified: CD8 (marker for T-cells), F4/80 (marker for macrophages) (*n=6-7*). Where *“n”* are displayed as individual points and represent the number of biologically replicates or animals. Graphs (mean ± s.e.m.) were compared by one-way ANOVA (**C-D**, **H, J**), followed by Tukey’s post-hoc test (*\*p<0.05, **p<0.01, ****p<0.0001*).

Next, we analyzed the immunopeptides eluted from MHC-I to assess the effects of FtY misincorporation on the immunopeptidome (**Figures 5D-E**). A majority of the peptides identified were 9-mers, consistent with the strong preference of MHC-I (**Figure S5B**). Approximately 75% of all Tyr (Y)-containing immunopeptides were labeled with heavy Tyr in control or high Tyr conditions, which is consistent with the percentage of ^13^C_9_-Tyr labelled HLA-A*24:02 (**Figure 5D**). Interestingly, approximately 5% of all Phe (F)-containing immunopeptides underwent FtY misincorporation in high Tyr condition, while controls exhibited <1% FtY substitutions (**Figure 5D**). We found that the identified neoantigens fell into three different types, designated as type I, II, and III neoantigens. In type I neoantigens, FtY misincorporation were detected in the core region of the immunopeptide but not in position 2 (P2) or 9 (P9) of the peptides, which interacts with the anchorage sites in MHC (**Figures 5E-F**)^47^. In the first type, immunopeptides were detected in all conditions, with the exception that high Tyr induced FtY substitutions on these same peptides (**Figures 5E-F**). Type II neoantigens are generated when FtY amino acid mutations or substitutions occur in the P2 or P9 of immunopeptides that allow them to bind to MHC. Type II neoantigens are strongly immunogenic because these immunopeptides are not presented normally, and when presented would expose an entirely novel or foreign core region of the immunopeptide, allowing T-cells to recognize and mount a response against previously unseen epitopes. Notably, Tyr has been shown to be among the anchor residues with the strongest binding affinity for HLA-A*24:02 P2^53–55^ anchor site, further suggesting that FtY occurrence could expand the repertoire of Type II neoantigens. Beyond Type I and II neoantigens, we also observed a new type of neoantigens in cancer cells grown in high Tyr, where immunopeptides are presented with or without FtY misincorporation. This new class of neoantigens are likely presented by FtY misincorporated MHC, which can alter their peptide binding groove to bind new immunopeptides (**Figures 5E-F**). This would be equivalent to an allograft rejection or more specifically, MHC mismatch-mediated allorecognition, which can lead to tumor-host rejection. Together, these findings indicate that FtY misincorporation can reshape the immunopeptidome, either by altering the peptide repertoire itself or by modifying MHC binding and presentation, thereby expanding the range of neoantigens displayed by cancer cells.

As FtY misincorporation can give rise to different types of neoantigens in cancers (**Figure 5F**), we asked if the anti-tumor effects of NTBC can be enhanced with immune checkpoint blockade (ICB) therapy. Mice harboring syngeneic PDAC orthotopic xenograft treated with or without NTBC, were injected with Fc-blocked (L234A L235A P329G (LALAPG)) IgG2c control or anti-PD-1 antibodies (**Figure 5G**). We observed that NTBC treatment alone decreased PDAC tumor burden by ∼40% (**Figure 5H**). Strikingly, anti-PD-1 therapy in combination with NTBC significantly decreased PDAC tumor burden by ∼80% (**Figure 5H**). The treatments had no significant effects on proliferation, as measured by phospho-histone H3, or on cell death, as assessed by cleaved caspase-3 (CC3) (**Figures S5C-D**). In contrast, the therapies significantly increased the recruitment of cytotoxic CD8⁺ T-cells and F4/80⁺ macrophages in PDAC tumors (**Figures 5I-J)**. Together, these data indicate that NTBC can enhance the efficacy of ICB therapy, likely increasing FtY misincorporation and the levels of neoantigens presented by MHC in PDAC cells.

### FtY errors can form new targetable FtY cell surface proteins

Because we found that FtY misincorporation occurs on cell surface proteins and affects MHC biology, we asked whether FtY-modified surface proteins could be directly targeted with biologics for cancer therapy (**Figure 6A**) besides the host immune response. Because no antibodies capable of recognizing FtY substitutions were available, we generated a FtY cell surface reporter and expressed it in PDAC cells. We mutated the critical Tyr8 (Y8) in the hemagglutinin (HA) tag (YPYDVPD**Y**A), which is necessary for anti-HA (clone: 12CA5) binding, fused it to a signal sequence and transmembrane domain, herein referred to as surface (s)HA FtY reporter (**Figure 6B**). As expected, plasma membrane sHA WT was detected with anti-HA on PDAC cell lines grown in control or high Tyr conditions (**Figure 6C** and **Figure S6A**). In contrast, plasma membrane sHA FtY was detected with anti-HA only in PDAC cells cultured in high-Tyr media and was undetectable under control conditions (**Figure 6C** and **Figure S6A**). This indicates that surface proteins with FtY substitutions can be targeted with engineered biologics, such as antibodies.

**Figure 6.**
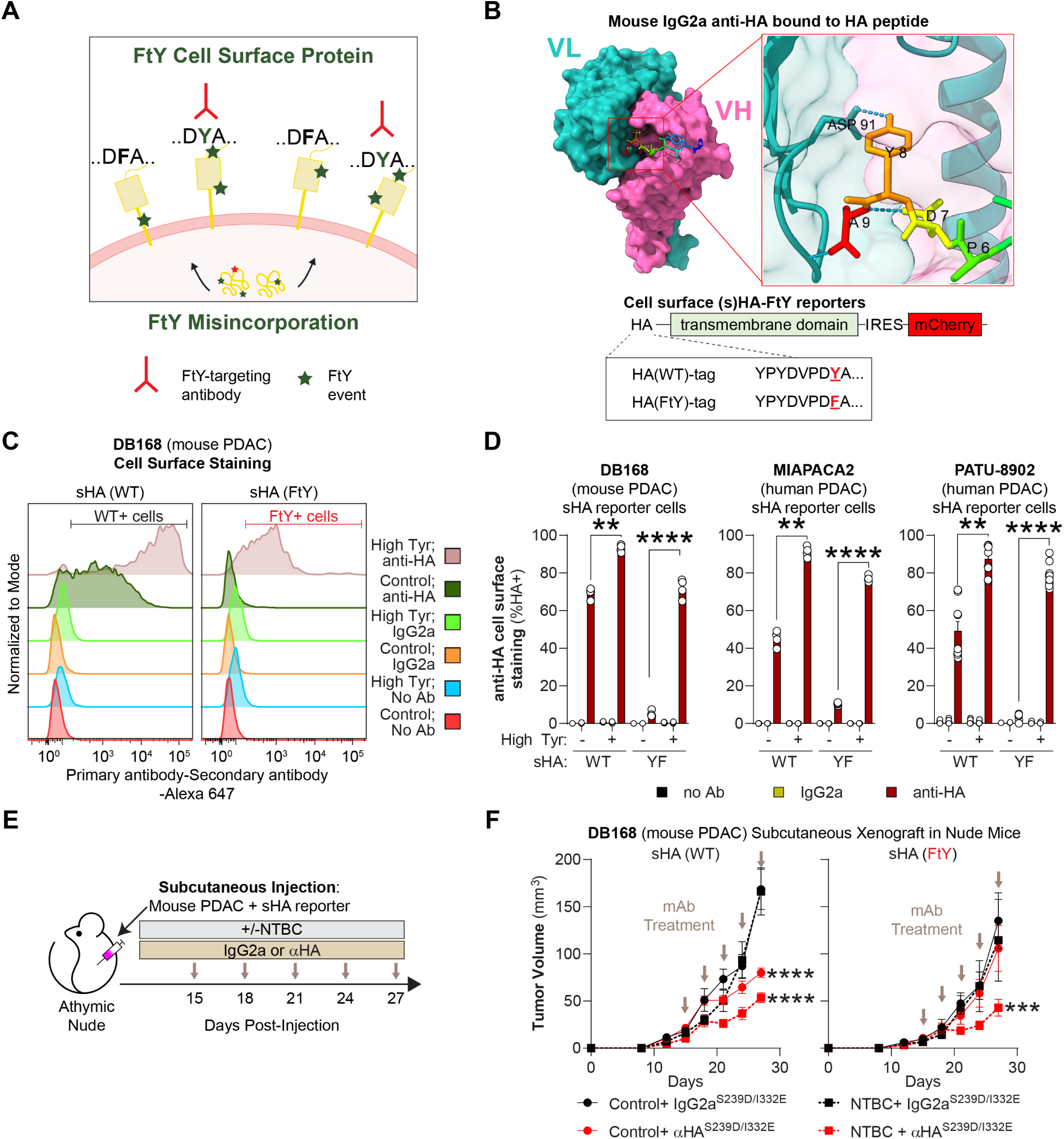
FtY errors on cell surface proteins can be targeted with biologics. **A**, Schematic illustration of FtY misincorporation of cell surface proteins being targeted through antibodies that can specifically recognize FtY misincorporated residues. **B**, Representation of mouse IgG2a anti-HA bound to HA peptide and schematic of the mutated Tyr8 in the hemagglutinin (HA) tag (YPYDVPDYA), fused to a signal sequence and transmembrane domain, referred to as surface (s)HA FtY reporters. PDB: 5XCU. **C**, Representative flow plots of cell surface (s) staining for sHA (WT) or sHA (FtY) in control and high Tyr conditions of DB168. Alexa 647 was used as secondary antibody against anti-HA (*n=3*). **D**, Quantification of anti-HA cell surface staining positive cells, comparing wild-type and YF reporter in control and high Tyr conditions. Mouse (DB168) and human (MIAPACA2, PATU-8902) PDAC cell lines were tested (*n=3*). **E**, Schematic of the *in vivo* experiment in athymic nude mice bearing subcutaneous PDAC xenografts expressing the sHA WT and FtY reporters, treated with or without NTBC. Animals were periodically (every three days) injected with IgG2a control or anti-HA antibodies. **F**, Tumor volume (mm³) measured over time in athymic nude mice subcutaneously injected with mouse PDAC cells (DB168) expressing sHA reporters (WT and FtY). Animals were treated with and without NTBC and they were subjected to antibody treatment (IgG2a control and anti-HA) (*n=5*). Where “*n*” represents the number of biologically independent experiments for each group and condition. Graphs (mean ± s.e.m.) were compared by one (**D**)- or two (**F**)-way ANOVA, followed by Tukey’s post-hoc test (*\*\*p<0.01, ***p<0.005, ****p<0.0001*).

Next, we evaluated if FtY cell surface proteins can be targeted to enhance anti-tumor therapies. To this end, we treated sHA-expressing PDAC cells grown in control or high Tyr:Phe conditions *in vitro* with an antibody-drug conjugate of anti-HA or IgG2a with a cleavable tubulin inhibitor, VcMMAF (valine-citrulline monomethyl auristatin F) (**Figure 6D and Figures S6B-D**). The growth of sHA WT-expressing PDAC cells grown in control and high Tyr:Phe conditions, were suppressed by anti-HA-VcMMAF, but not IgG2a-VcMMAF (**Figure S6E**). We found that anti-HA-VcMMAF treatment significantly reduced growth of sHA FtY-expressing PDAC cells grown in high Tyr:Phe media compared to control media (**Figure S6E**). This indicates that there are sufficient levels of FtY cell surface proteins that can be specifically targeted with biologics to enhance anti-tumor therapies.

Lastly, we tested if FtY cell surface proteins can be used to promote immune cell targeting to reduce tumor burden during PDAC tumorigenesis. We generated IgG2a anti-RSV (control) and anti-HA antibodies harboring S239D/I332E mutations in the Fc region, which have been shown to enhance macrophage antibody-dependent phagocytosis by increasing affinity for activating Fcγ receptors^56^. These experiments were performed in athymic nude mice (T-cell deficient) to minimize the effects of NTBC on neoantigen formation and tumor suppression, thereby isolating the impact of anti-FtY biologics on tumor burden (**Figure 6E**). We found that treatment with anti-HA^(S239E/I332E)^, but not IgG2a^(S239E/I332E)^, reduced subcutaneous tumor development of sHA WT-expressing PDAC cells grown in control or NTBC-treated athymic nude mice (**Figure 6F**). Because anti-HA^(S239E/I332E)^ can suppress PDAC tumor growth, we assessed whether it affects the tumor burden of sHA FtY-expressing PDAC cells. We found that anti-HA^(S239E/I332E)^ did not affect tumor growth of sHA FtY-expressing PDAC tumors in control mice, but significantly reduced tumor burden in NTBC-treated athymic nude mice (**Figure 6F**). Taken together, this indicates that FtY cell surface proteins also can be targeted *in vivo* with biologics, such as antibodies, to enhance anti-tumor therapies.

## DISCUSSION

Cancer immunotherapy, such as ICB, has evolved cancer treatment by blocking tumor immunosuppressive pathways and promoting immune mediated killing^1,2^. However, this approach shows limited success in many solid tumors, including PDAC, often because of low mutational burden and consequent poor immunogenicity^4^. In this work, we demonstrate that a translational error, such as FtY misincorporation, can be harnessed *in vivo,* through NTBC administration to improve immunotherapy efficacy. The NTBC-driven high Tyr within the tumor microenvironment promotes enhanced and selective tumor immunogenicity by increasing neoantigen generation and presentation *via* MHC, which provides new targets for anti-tumor therapy through biologics. Additionally, the combination of FtY-derived neoantigen generation and ICB amplifies T-cell response, enhancing the therapeutic efficacy of anti-PD-1 treatment.

Recent findings show that changes in mRNA translation fidelity, a.k.a. mistranslation, can reshape the protein landscape of cancer cells and even generate cancer specific neoepitopes^12,57^. For instance, Arginine (Arg)-to-Cysteine (Cys) (RtC) substitutions were reported to change the proteome landscape of lung cancer models^17^. These findings showed that RtC arises from a combined effect of Arg shortage and increased Cys availability in combination with oncogenic mutations associated with ferroptosis protection^17^. Bartok *et al.* in 2020 have shown that, under Tryptophan (Trp) deprivation, ribosomes stall at Trp codons in several cancer models, triggering frameshifts^58^. Additionally, Pataskar *et al*. in 2022 showed that Trp deprivation also produces aberrant peptides due to the replacement of Trp with Phe (WtF)^16^. This WtF mistranslation generates neoepitopes which exclusively arise in cancer, and are presented by HLA class I molecules that are recognized by T-cells^16^. Lastly, our study demonstrates for the first time that elevated Tyr combined with Phe depletion, resulting in a high Tyr:Phe imbalance, induces FtY misincorporation in mammalian cancer cells and increases mistranslation at both Phe codons (UU[U/C]), thereby elevating neoantigen levels.

Although, amino acid shortage and consequent tRNA misalignments were described before as main causes of mistranslation events^11,37^, our work and the latest findings demonstrate that other pathways can contribute to mistranslation occurrence and tuning. For instance, tRNA misalignment represents the key causal event of RtC in human lung cancer^17^, while misacylation is the key underlying mechanism of WtF mistranslation in melanoma, retina, breast, mammary, kidney and colorectal epithelial cells^16^. In 2014 Lu *et al.* observed FtY misincorporation in *Drosophila* harboring a mutated phenylalanyl-tRNA synthetase (*Farsb*), which increased Tyr mischarging on tRNA^Phe^ (Tyr-tRNA^Phe^)^29^. In *E. coli* FtY was shown to happen as well because Tyr-tRNA^Phe^ escapes proofreading by phenylalanyl-tRNA synthetase in stress conditions, and neither the elongation factor Tu nor the ribosome discriminate Phe and Tyr along the process^59,60^. However, our study demonstrates that FtY substitutions in mammalian cancer cells are driven by high Tyr:Phe without tRNA^Phe^ mischarging. Additionally, we observed that RNA modifications such as pseudouridylation can contribute to FtY misincorporation likely by stabilizing the tRNA structure. Pseudouridine (Ψ) is a post-transcriptional RNA modification that was demonstrated to enhance the function of transfer and ribosomal RNA, by stabilizing their structure in response to changing in cellular environments^45,61,62^. Interestingly, our model shows that FtY occurrence is favored by RNA pseudouridylation, adding a different layer to the conditions that can provoke mistranslation in mammalian cells and thereby opening a new avenue of investigation. Additionally, our findings also implicate the integrated stress response, specifically GCN2^63^, as a key regulator of FtY under conditions of Tyr:Phe imbalance. Although several ISR kinases could, in principle, be activated in this context, only GCN2 inhibition significantly reduced FtY misincorporation, whereas perturbation of PERK or eIF2α phosphorylation had no effect. This selectivity suggests that amino acid sensing pathways, rather than general translational stress responses, play a role in FtY occurrence. However, it is unclear how the GCN2 pathway would affect the FtY error rate in a p-eIF2α-independent manner.

By administering NTBC to mice, which inhibits HPD in the liver to systemically increase Tyr, we established the first FtY *in vivo* cancer model. Although NTBC is well known for its efficacy in preventing liver damage and hepatocellular carcinoma in patients with Tyrosinemia, only a few studies have reported potential anti-tumor effects of NTBC, including in colorectal cancer^64^ and partial responses in neuroblastoma^65^. By comparing syngeneic mouse models of pancreatic cancer, our study demonstrates for the first time that NTBC treatment reduces PDAC growth by activating the host immune response (macrophages and T-cells). These findings highlight a new potential application for this medication in cancer therapy.

The targeting of surface proteins on cancer cells is a well-established therapeutic strategy, with monoclonal antibodies, antibody-drug conjugates, and CAR-T cells serving as prominent examples^1^. Their key advantage is specificity, which also represents a major limitation, as target expression can be low or heterogeneous due to variable mutational burden across tumor types. Our work shows that, by manipulating FtY error rates both *in vitro* (Tyr:Phe) and *in vivo* (NTBC), new classes of neoepitopes can arise leading to increased immunogenicity and enhanced targeting specificity. Proteomic and immunopeptidomic analyses revealed that FtY misincorporation generates three distinct classes of neoantigens, including two derived from FtY-modified peptides and a third arising from FtY misincorporation within the MHC-I binding pocket itself. The first two types of neoantigens (presented by MHC class I) are peptide epitopes uniquely generated by tumor-specific genetic or molecular alterations and engage CD8⁺ cytotoxic T-lymphocytes to mediate direct killing of cancer cells. Notably, high Tyr conditions generated a novel class of cancer immunopeptides which can undergo FtY incorporation or not. This latter class is highly immunogenic because it is likely presented by FtY-altered MHC-I complexes, a situation analogous to MHC mismatch-mediated allorecognition, that occurs following transplantation of mismatched donor cells^66^. Therefore, FtY modified binding pocket and interaction with these new epitopes can drive tumor rejection. Hence, FtY occurrence amplifies PDAC immunogenicity by broadening the repertoire of immunopeptides beyond the conventional endogenous tumoral epitopes^67^. This creates favorable conditions for targeting PDAC with immunotherapy. Building on these findings, we showed that repurposing the FDA-approved drug NTBC in combination with ICB enhanced the efficacy of anti-PD-1 therapy, reducing tumor burden by 80% in PDAC mouse models. Finally, we demonstrate that FtY-derived peptides can be efficiently targeted by antibodies, including anti-HA^(S239E/I332E)^ and anti-HA-VcMMAF, both *in vitro* and *in vivo*, enabling therapeutic targeting of PDAC, one of the most refractory tumors to immunotherapy^25^. Overall, our findings are consistent with clinical observations that PDAC patients with higher immunogenic neoantigens exhibit improved responses to ICB therapies^7–10^.

In conclusion, we demonstrate that FtY translational error can be harnessed to treat PDAC and potentially other solid tumors, holding significant promise as a novel therapeutic strategy in clinical translation.

### Limitations of the study

Although we have shown that tRNA^Phe^ aminoacylation is not affected upon FtY inducing conditions in mammalian cancer cells, the full mechanism underlying mistranslation in this context remains unclear and requires further investigation. For this purpose, future studies will characterize the role of GCN2 amino acid sensing pathway and pseudouridyne synthase activity on tRNA^Tyr^.

Although we also demonstrated the feasibility of modulating the Tyr:Phe ratio of tumors, future studies will be required to develop more precise and controlled approaches for tuning amino acid availability within the tumor microenvironment, including Tyr and Phe.

NTBC is a FDA approved drug to treat Tyrosinemia and Alkaptonuria patients and our study demonstrates that NTBC has potential applicability in cancer treatment. NTBC associated adverse effects reported by Tyrosinemia and Alkaptonuria patients, such as keratitis, conjunctivitis, irritability, and mood changes, are thought to be indirect consequences of elevated Tyr levels. Although we did not observe such effects in our model, it will be essential to provide a rigorous clinical evaluation in cancer patients, including comprehensive safety and tolerability monitoring. These considerations underscore the importance of developing more precise strategies to control amino acid availability within tumors, enabling localized modulation of Tyr and Phe levels while minimizing systemic toxicity.

## Acknowledgements

We acknowledge the New York University Langone Health (NYULH) Experimental Pathology Research Laboratory, Cytometry and Cell Sorting Laboratory (RRID: SCR_019179) and Proteomics Laboratory for their assistance. These shared resources are partially supported by P30CA016087. R.S.B. is a recipient of the NYU whitehead fellowship for junior faculty in biomedical sciences, and the William Guy Forbeck Scholar program. W.C.T. is supported by the diversity supplement in the National Cancer Institute (NCI) grant (R37CA289040). This work was supported by NCI Grants R37CA289040 to R.S.B and partially supported by the NexTGen team supported by the Cancer Grand Challenges partnership funded by Cancer Research UK (CGCATF-2021/100038 to M.Y) and the National Cancer Institute (CA290738-01 to M.Y.), The Mark Foundation for Cancer Research, NIH Director’s New Innovator Award (1DP2CA301080 to M.Y.). M.Y. is the Bakewell Foundation-Rachleff Innovator of the Damon Runyon Cancer Research Foundation (DRR-86-25) and Pershing Square Sohn Cancer Prize.

## Author Contributions

R.S.B. conceived and guided the research, designed and performed some of the experiments, analyzed and interpreted the data. V.C., M.K., W.C.T., and N.R.B. performed, analyzed, and interpreted the data of the flow cytometry, fluorescent imaging experiments, biochemistry, and mouse experiments. M.K., and M.Y. performed the immunopeptide purification for proteomic analysis. I.C. and B.U. prepared, ran and analyzed samples for proteomics. A.S. and D.E.B. performed mouse surgeries for xenograft experiments. V.C. and R.S.B. wrote and prepared the manuscript. All the authors critically analyzed data, edited, and approved the manuscript.

## STAR★ Methods

### RESOURCE AVAILABILITY

#### Lead Contact

Further information and requests for reagents may be directed to, and will be fulfilled by the corresponding author Robert. S. Banh.

#### Material availability

The unique reagents generated in this study are available from the Lead Contact Robert. S. Banh.

#### Data and code availability

The mass spectrometric raw files are accessible at the MassIVE Repository under accession MSV000102326 and the ProteomeXchange Repository under accession PXD080435.

All codes used in this study were publicly available from published studies as indicated.

### EXPERIMENTAL MODEL AND SUBJECT DETAILS

#### Cell lines

MIAPACA2, PATU-8902, Kelly, SKNAS, MDA-MB-231, HEC-1-A, NCI-H441, SKNDZ, HEK293T and HIEC-6 cell lines were purchased from the American Type Culture Collections (ATCC) and Deutsche Sammlung von Mikroorganismen und Zellkulturen (DSMZ). Primary mouse cortical neurons from C57BL/6 mice were purchased from ThermoFisher Scientific. Primary mouse embryonic fibroblast was derived from C57BL/6 E12.5-E13.5 embryos. Mouse pancreatic ductal adenocarcinoma (PDAC) cell lines, HY19636 and DB168, were derived from *Kras^LSL-G12D+^*; *TP53^flox/flox^*; *p48-Cre* mouse models of PDAC. None of the cell lines used in this study are found in the ICLAC or NCBI Biosample databases of commonly misidentified cell lines. Cell lines were routinely verified to be negative for mycoplasma by PCR. Cell lines were authenticated by periodic fingerprinting and visual inspection, and low passage cultures were carefully maintained in a central lab cell bank^68^. Where indicated, cells were infected with lentivirus-expressing specific cDNAs and selected with puromycin (2 µg/mL) and/or blasticidin (10 µg/mL), respectively. All cell lines were grown and maintained in DMEM+10%FBS at 37°C in a humidified atmosphere of 95% air and 5% CO_2_, or in the officially recommended media. See **Key Resource Table** for the complete list of cell lines.

### METHOD DETAILS

#### Reagents

Chemicals and antibodies were purchased at the specified manufacturer. Antibodies were used for immunoblotting or immuno-staining at manufacturer-recommended concentrations (See **Key Resource Table** for complete list of reagents).

#### Growth Assays

For growth assays, cells were seeded into 96-well plates and allowed to adhere overnight. The following day, cells were rinsed with PBS and switched to phenol red-free DMEM (25 mM glucose, 4 mM glutamine) supplemented with 10% dialyzed FBS and the indicated concentrations of Phe or Tyr. Cell growth was monitored over time using the Cytation C10 imaging platform (Agilent) integrated with a BioSpa incubator (Agilent).

#### Generation of Phe-to-Tyr (FtY) reporters

Wild-type (WT) and FtY mutants of cDNAs for EGFP, mCardinal, Katushka2S, and surface HA were cloned into pLVX-EF1a-INSERT-IRES-mCherry or -IRES-zsGreen lentiviral expression plasmid construct. FtY reporter mutants are as follows, EGFP Y66F, mCardinal Y67F, Katushka2S Y68F, and HA Y8F. Cells were infected with lentivirus-expressing WT and FtY reporter cDNAs.

#### Detection of FtY misincorporation of fluorescent reporters by flow cytometry or fluorescence live-cell imaging

EGFP, mCardinal, Katushka2S, mCherry and zsGreen fluorescence were measured by flow cytometry as previously described^23^. Briefly, cells were cultured in DMEM supplemented with 10% dialyzed FBS and Pen/Strep under varying concentrations of Phe and Tyr for 72 hours, as indicated. Following incubation, cells were trypsinized, neutralized with a defined trypsin inhibitor, and pelleted by centrifugation at 300 × g (Beckman Coulter). Pellets were resuspended in HBSS containing 1% dialyzed FBS, analyzed on a Yeti ZE5 cell analyzer (Bio-Rad), and processed using FlowJo software. mCherry^+^ or zsGreen^+^ cells were analyzed for fluorescence. EGFP^+^, mCardinal^+^, or Katushka2S^+^ gates were drawn based on empty vector controls or FtY reporters when grown in control media. The percentage of EGFP^+^, mCardinal^+^, or Katushka2S^+^ cells expressing WT or FtY reporters was calculated and plotted.

Fluorescence live-cell imaging was performed to monitor mCardinal, Katushka2S, and zsGreen fluorescence in 96-well format using the Cytation C10 (Agilent) coupled with a BioSpa (Agilent). zsGreen⁺ cells expressing WT or FtY reporters were tracked for mCardinal or Katushka2S fluorescence. Thresholds for mCardinal⁺ and Katushka2S^⁺^ were determined based on fluorescence in empty vector controls or FtY reporter cells grown in control media. The percentage of mCardinal⁺ or Katushka2S⁺ cells expressing FtY reporters was calculated and plotted.

#### Detection of FtY misincorporation of sHA reporters by flow cytometry

A signal sequence was cloned in front of HA-tag cDNA followed by PDGFR transmembrane (PDGFRtm) domain to express HA wild-type (WT) or Y8F mutant (FtY reporter) on the cell surface (sHA). Cells expressing sHA were cultured in DMEM supplemented with 10% dialyzed FBS and Pen/Strep under varying concentrations of Phe and Tyr for 24-72 hours, as indicated. Following incubation, cells were trypsinized, neutralized with a defined trypsin inhibitor, and pelleted by centrifugation at 300 × g (Beckman Coulter). Pellets were resuspended in HBSS containing 1% dialyzed FBS, analyzed on a Yeti ZE5 cell analyzer (Bio-Rad), and processed using FlowJo software. mCherry^+^ or zsGreen^+^ cells were analyzed for fluorescence. EGFP+, mCardinal^+^, or Katushka2S^+^ gates were drawn based on empty vector controls or FtY reporters when grown in control media. The percentage of EGFP^+^, mCardinal^+^, or Katushka2S^+^ cells expressing WT or FtY reporters were measured and plotted.

#### Antibody-drug conjugate (ADC) treatment in culture

VcMMAF (Valine–Citrulline–linked Monomethyl Auristatin F) was conjugated to IgG2b anti-RSV or anti-HA antibodies using the oYo-linked VcMMAF reagent (AlphaThera) according to the manufacturer’s instructions. Briefly, oYo-linked VcMMAF was combined with the indicated antibodies and photo-crosslinked using AlphaThera’s LED photo-crosslinking device, which emits non-damaging 365-nm light, for 2 hours at 4°C.

For ADC treatment in culture, cancer cells expressing sHA WT or FtY reporters were seeded into 96-well plate and allowed to adhere overnight. The next day, the cells were washed with PBS and cultured with phenol red-free DMEM supplemented with 10% dialyzed FBS with the indicated concentration of Phe and Tyr.

#### <u>S</u>table Isotope <u>L</u>abelling of <u>A</u>mino acids in <u>C</u>ell culture (SILAC) with ^13^C_9_-Tyrosine

To monitor the levels of newly synthesized proteins, cells were washed in PBS and switched to phenol red-free DMEM without Phe and Tyr and, supplemented with 10% dialyzed FBS and Phe or^13^C_9_-Tyr at the indicated concentrations for 72 hours. Cells were prepared for immunoprecipitation, cell surface biotinylation pulldown, MHC-I pulldown and immunopeptidomics before being sent to the NYULMC Proteomics Laboratory (New York, NY, USA) for sample prep, processing, and analysis as described below.

#### Katushka2S-FLAG immunoprecipitation

Cells expressing Katushka2S-FLAG were cultured in phenol red-free DMEM supplemented with 10% dialyzed FBS and Pen/Strep under the indicated concentrations of Phe and ^13^C_9_-Tyr for 72 hours. Whole-cell lysates were prepared using Tris-NaCl-EDTA (TNE) lysis buffer (50 mM Tris-HCl pH 8.0, 150 mM NaCl, 2 mM EDTA, 1% NP-40) supplemented with protease (Thermo Fisher Scientific) and phosphatase (10 mM NaF, 1 mM Na_3_VO_4_, 10 mM β-glycerophosphate, and 10 mM sodium pyrophosphate) inhibitors. Protein lysates were quantified using Bradford Assay (Thermo Fisher Scientific), and equal protein was incubated with magnetic anti-FLAG M2 beads (Millipore) for 1 hour at 4°C. Beads were washed with TNE buffer followed by PBS. Proteins were eluted with 3xFLAG peptide (Millipore) in PBS, and submitted to the NYULMC Proteomics Laboratory.

#### Cell surface protein biotinylation and pulldown

Cell surface protein enrichment was performed using the Pierce™ Cell Surface Biotinylation and Isolation Kit (Thermo Fisher Scientific) according to the manufacturer’s instructions. Briefly, cells were cultured in phenol red–free DMEM supplemented with 10% dialyzed FBS and Pen/Strep under the indicated concentrations of Phe and ^13^C_9_-Tyr for 72 hours. Cells were then labeled with EZ-Link Sulfo-NHS-SS-Biotin, lysed, and subjected to streptavidin pulldown. Bound proteins to streptavidin beads were submitted to the NYULMC Proteomics Laboratory for processing and mass spectrometry analysis. For GO enrichment, the top 100 proteins identified in each condition were analyzed using the Database for Annotation, Visualization and Integrated Discovery (DAVID), querying the GO:Cellular Component ontology.

#### Major histocompatibility complex I (MHC-I) pulldown and immunopeptidomics Sample Processing

MHC-I and immunopeptides were enriched as described before^69–71^. Briefly, SKNAS cells were grown in phenol red–free DMEM supplemented with 10% dialyzed FBS and Pen/Strep under the indicated concentrations of Phe and ^13^C_9_-Tyr for 72 hours. Cells were lysed in 10 mM CHAPS/PBS (AppliChem/Lonza) supplemented with protease inhibitors (Complete; Roche). HLA molecules were purified overnight using the pan-HLA class I-specific monoclonal antibody W6/32 conjugated beads. pMHC complexes were eluted by repeated addition of 0.2% trifluoroacetic acid (Merck). Elution fractions E1–E4 were pooled, and free MHC ligands were separated by ultrafiltration using centrifugal filter units (Amicon, Merck Millipore). MHC ligands were then extracted and desalted from the filtrate using ZipTip C18 pipette tips (Merck Millipore) and eluted in 35 µl acetonitrile (Merck)/0.1% trifluoroacetic acid. Following elution of immunopeptides, immunopurified HLA were submitted for proteomic digestion and analysis. HLA proteins were reconstituted in 100 mM ammonium bicarbonate, reduced with 20 mM DTT (1 hour at 57°C and 700 rpm), and alkylated with iodoacetamide (45 minutes at 23°C and 700 rpm). Enzymatic digestion was performed with 0.32 µg of trypsin (12 hours at 23°C and 700 rpm). In addition, eluted immunopeptides were submitted for proteomic analysis.

#### Liquid chromatography–coupled mass spectrometry

1/3^rd^ of the digested HLA peptides were acidified to 0.1% formic acid and loaded onto an Evosep C18 tip for subsequent analysis by liquid chromatography-tandem mass spectrometry (LC-MS/MS). LC separation was performed online on an Evosep One LC utilizing a Dr Maisch C18 AQ, 1.9 µm beads (150 µm ID, 15 cm long, cat#EV1106) analytical column. Peptides were gradient eluted from the column directly to a timsTOF HT mass spectrometer (Bruker Daltonics) using a 44 minutes Evosep method (30SPD) at a flow rate of 500 nL/min. The mass spectrometer was operated in data-dependent acquisition mode (DDA) using Parallel Accumulation Serial Fragmentation (PASEF). Full MS spectra were acquired with a target intensity of 2e4, a maximum accumulation time of 100 ms, and scan range of 100 to 1700 m/z. Top 10 CID PASEF-MS/MS spectra were collected for precursors meeting the intensity threshold of 2.5e3. Precursor target intensity was set to 2e4, maximum accumulation time of 100 ms, ramp rate of 9.42 Hz, collision energy of 20-59 over an inverse mobility range of 0.6-1.60, isolation window of 2-3 m/z over the scan range, and 24s exclusion time. The PASEF precursor region window was used to exclude most 1+ ions based on their mobility.

1/3^rd^ of the MHC-bound peptides were acidified to 0.1% formic acid and loaded onto an Evosep C18 tip for subsequent analysis by liquid chromatography-tandem mass spectrometry (LC-MS/MS). LC separation was performed online on an Evosep One LC utilizing a Dr Maisch C18 AQ, 1.9 µm beads (150 µm ID, 15 cm long, cat#EV1106) analytical column. Peptides were gradient eluted from the column directly to a timsTOF HT mass spectrometer (Bruker Daltonics) using a 44 minutes Evosep method (30SPD) at a flow rate of 500 nL/min. The mass spectrometer was operated in data-dependent acquisition mode (DDA) using Parallel Accumulation Serial Fragmentation (PASEF). Full MS spectra were acquired with a target intensity of 2e4, a maximum accumulation time of 150 ms, and scan range of 100 to 1700 m/z. Top 8 CID PASEF-MS/MS spectra were collected for precursors meeting the intensity threshold of 1.5e3. Precursor target intensity was set to 2e4, maximum accumulation time of 150 ms, ramp rate of 6.41 Hz, collision energy of 20-59 over an inverse mobility range of 0.6-1.60, isolation window of 2-3 m/z over the scan range, and 24s exclusion time. The PASEF precursor region was modified to include all ions above 800 m/z for MS/MS regardless of mobility (and charge).

The mass spectrometric raw files are accessible at the MassIVE Repository under accession MSV000102326 and the ProteomeXchange Repository under accession PXD080435.

#### MS Data Analysis

Resulting MS/MS spectra from HLA peptides are searched against the Human database from UniProt (reviewed proteins only; with isoforms; retrieved 07 Dec 2023), sequences for the HLA isoforms present in SKNAS cells, and the universal contaminant protein database (UCP; retrieved 28 Feb 2023) using Byonic v5.5.2 (Protein Metrics). The following variable modifications were included: Tyr->hTyr (+9.030193 @ Y), Phe->hTyr (+25.025108 @ F). An automatic peptide-level FDR and 1% protein-level FDR was imposed. 2 peptides per protein were required to make the protein ID. Additionally, a peptide-level score cutoff of 300 and logprob of 2 was used to filter for high quality spectra.

Resulting MS/MS spectra from immunopeptide samples are searched against the Human database from UniProt (reviewed proteins only; with isoforms; retrieved 07 Dec 2023) and the universal contaminant protein database (UCP; retrieved 28 Feb 2023) using Byonic v5.5.2 (Protein Metrics). A no-enzyme seach was used. The following variable modifications were included: Tyr->hTyr (+9.030193 @ Y), Phe->hTyr (+25.025108 @ F). No FDR was applied. Instead, a peptide-level score cutoff of 300 and logprob of 2 was used to filter for high quality spectra.

#### Cell Surface Proteomics

##### Mass spectrometry sample processing

The Pierce™ Cell Surface Biotinylation and Isolation Kit (Thermo Fisher Scientific) was used to enrich for cell-surface proteins. Briefly, cell lysates were added to the spin column and incubated for 30 minutes at room temperature before centrifugation to remove unbound protein. Bound proteins were washed 4x with ammonium bicarbonate, discarding the wash by centrifugation through the spin-column. Beads were incubated with 5% SDS, 100 mM Tris (pH=8), 10 mM TCEP, 20 mM iodoacetamide (IAD) for 30 min at room temperature. The presence of TCEP breaks the Sulfo-NHS-SS-Biotin, releasing protein from the beads. Eluates were collected by centrifugation. 50% of the sample was used for downstream processing. Proteins were precipitated on magnetic SP3 beads (250 µg/sample) by 2× dilution with EtOH and then washed on beads three times with 180 µL of 85% EtOH. Enzymatic digestion was performed in 100 µL of 50 mM Tris (pH=8) with 0.4 µg of trypsin (8 hours at 37◦C and 700 rpm). The resulting peptides were transferred into clean tubes and acidified with formic acid to pH=2. 1/100^th^ (Human control samples; Mouse samples) or 1/10^th^ (Human high Tyr samples) of the digested peptides were loaded onto an Evosep C18 tip for subsequent analysis by liquid chromatography-tandem mass spectrometry (LC-MS/MS).

##### Liquid chromatography–coupled mass spectrometry

LC separation was performed online on an Evosep One LC utilizing a Dr Maisch C18 AQ, 1.9 µm beads (150 µm ID, 15 cm long, cat#EV1106) analytical column. Peptides were gradient eluted from the column directly to an Orbitrap HFX mass spectrometer (Thermo Fisher Scientific) using 88 minute extended Evosep method (15SPD) at a flow rate of 220 nL/min. The mass spectrometer was operated in data-dependent acquisition mode (DDA). High resolution full MS spectra were acquired with a resolution of 45,000, an AGC target of 3e6, with a maximum ion time of 45 ms, and scan range of 400 to 1500 m/z. Top 20 HCD MS/MS spectra were collected using the following instrument parameters: resolution of 15000, AGC target of 1e5, maximum ion time of 120 ms, one microscan, 2 m/z isolation window, first mass 120, NCE of 27. The mass spectrometric raw files are accessible at the MassIVE Repository under accession MSV000102326 and the ProteomeXchange Repository under accession PXD080435.

##### MS Data Analysis

Resulting MS/MS spectra are searched against the Human database from UniProt (reviewed proteins only; with isoforms; retrieved 27 Jan 2025) or the Mouse database from UniProt (reviewed proteins only; with isoforms; retrieved 27 Jan 2025) and the universal contaminant protein database (UCP; retrieved 28 Feb 2023) using Byonic v5.9.5 (Protein Metrics). The following variable modifications were included: Tyr->hTyr (+9.030193 @ Y), Phe->Tyr (+15.994915 @ F), Phe->hTyr (+25.025108 @ F). An automatic peptide-level FDR and 1% protein-level FDR was imposed. 2 peptides per protein were required to make the protein ID. Additionally, a peptide-level score cutoff of 300 and logprob of 2 was used to filter for high quality spectra. For differential expression analysis, data was further analyzed using the multi-protein quantification node in Byos (v5.11). Only peptides identified in at least two samples within the same condition were included for quantification. Match-between-runs was enabled for samples within the same condition. Protein quantification was based on the top three peptides, using only the highest-intensity charge state for each peptide. Where applicable, unique peptides were prioritized over shared peptides. Resulting protein abundance values were median normalized prior to statistical analysis. Welch’s *t-test* with Benjamini–Hochberg multiple hypothesis testing correction was applied to calculate p-values and q-values for proteins identified in at least two samples per condition. Proteins were considered significantly different using thresholds of fold change >2 and q-value <0.05.

#### FtY Misincorporation by proteomics

FtY misincorporation was quantified by measuring the number of peptide-spectral matches (PSMs) in which ^13^C_9_-Tyr was detected in place of a Phe residue within Phe-containing peptides. Newly synthesized peptides were identified by quantifying Tyr-containing PSMs that incorporated ^13^C_9_-Tyr instead of unlabeled Tyr. Because the FtY assay begins immediately after switching cells into media containing ^13^C_9_-Tyr, the FtY misincorporation rate was calculated by normalizing the fraction of Ft[^13^C_9_-Y] PSMs to the percentage of newly synthesized ^13^C_9_-Tyr-labeled PSMs.

#### In vitro mRNA Transcription and transfection

*In vitro* transcription of RNA was performed using the HiScribe^®^ T7 High Yield RNA Synthesis Kit (New England Biolabs) according to the manufacturer’s instructions. Briefly, linear DNA templates containing the T7 promoter sequence were used as templates for transcription reactions assembled with the provided T7 RNA polymerase, nucleoside triphosphates, and reaction buffer (see the **Key Resource Table** for a complete list of reagents). Transcription reactions were incubated under the recommended conditions to generate RNA, followed by DNase I treatment to remove the DNA template. The RNA was then purified according to the kit protocol, quantified, and used for transfection with Lipofectamine (Thermo Fisher Scientific) according to the manufacturer’s instructions. Cells were transfected with *in vitro* transcribed U-, 5-methoxyU- (5moU), Ψ-, N1-methyl Ψ (m1Ψ)-modified mRNA of mCardinal WT or Y67F (FtY) respectively. Cells were cultured in phenol red-free DMEM supplemented with 10% dialyzed FBS and Pen/Strep under varying concentrations of Phe and Tyr for 48 hours, as indicated. Fluorescence live-cell imaging was performed to monitor mCardinal and zsGreen fluorescence in 96-well format using the Cytation C10 (Agilent) coupled with a BioSpa (Agilent).

#### Immunoblotting

Whole-cell lysates were prepared in modified RIPA buffer (50 mM Tris-HCl pH 8.0, 150 mM NaCl, 2 mM EDTA, 1% NP-40, 0.1% SDS; sodium deoxycholate omitted) supplemented with protease (Thermo Fisher Scientific) and phosphatase inhibitors (10 mM NaF, 1 mM Na₃VO₄, 10 mM β-glycerophosphate, 10 mM sodium pyrophosphate). Protein concentrations were determined by Bradford assay, and equal amounts of lysate were resolved on 4-12% gradient Bolt gels (Thermo Fisher Scientific) and transferred using Tris-glycine buffer containing 10-15% methanol. Membranes were incubated with primary antibodies at manufacturer-recommended dilutions and visualized using IRDye secondary antibodies on an Odyssey Infrared Imaging System (Li-Cor Biosciences). Images were processed with Image Studio Lite (Li-Cor Biosciences).

#### Immunofluorescent imaging

Cells were washed in PBS and fixed in 4% methanol-free paraformaldehyde (PFA) for 15mins at room temperature (RT). Fixed cells were permeabilized using 0.1% triton-x-100 in PBS for 10 mins at RT, blocked in 4% goat serum for 2 hours at RT or overnight at 4°C. Samples were stained with the indicated primary antibody overnight at 4°C, washed three times in PBS, stained with anti-mouse or -rabbit AlexaFluor PLUS secondary antibodies (Thermo Fisher Scientific) for 1 hour at RT, followed by three washes in PBS and DAPI staining with ProLong™ Gold Antifade (Thermo Fisher Scientific). The samples were imaged using a scanning disk confocal microscope, the Cytation C10 (Agilent). Images were processed and analyzed using the Gen5 software (Agilent).

#### tRNA pulldown, decharging and liquid chromatography mass spectrometry (LC-MS)

Mature tRNA^Phe^ or tRNA^Tyr^ were enriched as described^72,73^. Briefly, cells were grown in control or High Tyr media for 72 hours and RNA was isolated using RNAzol RT (Sigma) following the manufacturer’s instructions. Equal amounts of small RNA were incubated with streptavidin magnetic beads pre-loaded with biotinylated probes specific for tRNA^Phe^ (5′-TGCYGAAACCCGGGATYGAACCAGGGACCT/3Bio/-3′) or tRNA^Tyr^ (5′-TCCTTCGAGCCGGASTCGAACCAGCGACCT/3Bio/-3′). Binding was performed at 50°C for 1 hour with shaking at 1,000 rpm, followed by 30 minutes of rotation at room temperature. Beads were washed once with 3× SSC (pH 4.8), twice with 1× SSC (pH 4.8), and twice with 0.1× SSC (pH 4.8). Probe-bound tRNAs were eluted in 10 µL 1× SSC (pH 4.8) at 80°C for 2 minutes. One microliter of the eluate was analyzed on 10% TBE-Urea gels stained with SybrGold (Thermo Fisher Scientific). The remaining eluate was deacylated in 40 µL ammonium formate (pH 10) for 1 hour at 37°C. Metabolites were extracted using methanol:H₂O:chloroform (46:23:31) supplemented with isotopically labeled amino acid standards, vortexed for 10 minutes at 4°C, and centrifuged at 21,400 × g for 10 minutes. The aqueous layer was dried by SpeedVac, resuspended in LC-grade water, and subjected to LC-MS.

#### Metabolomics

Polar metabolites were separated using a Vanquish Duo high pressure liquid chromatography (HPLC) system coupled to an Atlantis Premier BEH Z-HILIC VanGuard Fit column (2.1 × 150 mm, 1.7 µm). The column temperature was maintained at 30°C, and 2 µL of sample was injected with a 1:1 post-column analytical flow split. Chromatographic separation was performed at 0.375 mL/min using Buffer A (10 mM ammonium formate, pH 9) and Buffer B (acetonitrile). The gradient was as follows: 80% B (0-0.375 min), 80-70% B (0.375-6.75 min), 70-20% B (6.75-13.125 min), 20% B (13.125-15 min), 20-80% B (15-15.375 min), and 80% B (15.375-20 min). Mass spectrometry was performed on an Orbitrap Exploris 120 equipped with a heated electrospray ionization (HESI) source using a Top4 method over 20 minutes. The spray voltage was set to 2.7 kV in both positive and negative modes, with an ion transfer tube temperature of 325°C and vaporizer temperature of 350°C. Full MS scans were acquired at 30,000 resolution across 67-1000 m/z in profile mode. Peak heights were quantified using Xcalibur (Thermo Fisher Scientific) and corrected for natural isotopic abundance.

#### Mouse pancreas orthotopic and subcutaneous xenografts

All animal procedures were approved by the NYULMC Institutional Animal Care and Use Committee (IACUC; Protocol #PROTO202100059 and IA16-00507). Mice were 7-8 weeks old and had not undergone any prior procedures.

For orthotopic xenografts, female C57BL/6 or immunocompromised athymic nude mice (CrTac:NCr-Foxn1^nu^) were placed on control or nitisinone (NTBC; 16 mg/mL) in the drinking water for three days prior to surgery. Mice were anesthetized with ketamine (120 mg/kg) and xylazine (10 mg/kg), and 1 × 10^4^ HY19636 or DB168 mouse PDAC cells suspended in 20 µL of 50% growth factor-reduced Matrigel (BD Science) were injected into the pancreas. Post-operative analgesia was provided with buprenex every 12 hours for 48 hours. For antibody studies, IgG2c anti-RSV or anti-PD-1 (SydLab) was administered intraperitoneally at 200 mg/kg every three days beginning one week after implantation and continued for the duration of the experiment.

For subcutaneous xenografts, female athymic nude mice (CrTac:NCr-Foxn1^nu^) were similarly pre-treated with control or NTBC water for three days. A total of 1 × 10^6^ PDAC cells suspended in 20 µL of 50% growth factor-reduced Matrigel were injected into the flank. IgG2b anti-RSV or anti-HA (BioIntron) was administered intraperitoneally at 200 mg/kg every three days starting one week after tumor implantation. Tumor dimensions were measured weekly with calipers, and volumes were calculated and plotted.

At experimental endpoints, tumors were collected for histological and biochemical analyses. All animals were housed in an ABSL-2 facility with controlled temperature and a 12-hour light/dark cycle. Husbandry was provided by NYULMC DCM staff, and food and water were available *ad libitum*.

#### Mouse plasma and tumor studies

Blood was collected by retro-orbital bleeding, and plasma was isolated for metabolomic analysis. At the experimental endpoint, tumors were excised and weighed. A piece of the tumor was frozen for metabolomic analysis. Briefly, tumors pieces were weighed and extracted using methanol:H₂O:chloroform (46:23:31) supplemented with isotopically labeled amino acid standards, vortexed for overnight at 4°C, and centrifuged at 21,400 × g for 10 minutes. The aqueous layer was dried by SpeedVac, resuspended in LC-grade water, and subjected to LC-MS metabolomics.

The remaining tumor pieces were fixed in 10% neutral-buffered formalin and embedded in paraffin for histological processing. Sectioning, hematoxylin and eosin (H&E) staining, immunohistochemical staining, and slide scanning were performed by the NYULMC Experimental Pathology Research Laboratory (New York, NY, USA).

#### FtY misincorporation measurements of tumors by flow cytometry

Tumor samples were processed into single-cell suspension preparation following a protocol adapted from Yamamoto *et al.* (2020)^6^. Excised tumors were mechanically dissociated using sterile scissors into a fine paste and incubated in 3 mL of freshly prepared Tumor Digestion Mix (1 mg/mL Collagenase IV, 100 μg/mL DNase I, 10 mM HEPES, 1% dialyzed FBS, and 2% Antibiotic Antimycotic mix in HBSS) for 40 minutes at 37°C in the dark, with gentle agitation every 10 minutes. Following digestion, samples were pelleted by centrifugation at 300 rcf for 3 minutes, washed twice in HBSS containing 10% dialyzed FBS, and resuspended in 500 μL of the same solution. The cell suspension was passed through a 40 μm nylon mesh strainer to remove any tissue debris. 4.5 mL of Ammonium-Chloride-Potassium (ACK) (Thermo Fisher Scientific) red blood cell lysis buffer was added to the cell suspension (10:1) and incubated at 4°C for 10 minutes in the dark. Cells were then centrifuged at 300 x g for 3 minutes and resuspended in 100 μL flow cytometry (FCM) buffer (10% dialyzed FBS and 10 mM HEPES in HBSS). The cell suspension was transferred to a new vessel for flow cytometry, such as a 96-well V-bottom plate and incubated for 30 minutes at 4°C to block non specific binding. Sequentially, cells were centrifuged at 300 x g for 3 minutes, stained with anti-HA (1:100) in FCM, and incubated for 30 minutes at 4°C. Next, the same steps were repeated to stain with AlexaFluor Plus 647-conjugated secondary antibody (1:2000) (Thermo Fisher Scientific), and BUV395-conjugated anti-CD45 monoclonal antibody, with intermediate washes in FCM buffer. Stained cells were resuspended in 100 μL HBSS containing 10% dialyzed FBS and FxCycle Violet (as per manufacturer’s instructions) (Thermo Fisher Scientific) for viability assessment. Samples were analyzed on a ZE5 flow cytometer (BioRad).

#### Immunohistochemistry

Paraffin sections were deparaffinized and antigens were unmasked, blocked, stained with CD8, F4/80, phospho-histone H3, or cleaved caspase and developed by the NYULMC Experimental Pathology Research Laboratory (NYULMC, New York, NY, USA). Slides were scanned at the NYULMC Experimental Pathology Research Laboratory (NYULMC, New York, NY, USA) and whole tissue staining was quantified by Aperio ImageScope software (Leica Biosystems) in non-necrotic areas.

### QUANTIFICATION AND STATISTICAL ANALYSIS

Sample sizes (*n*), what “*n*” represents, definition of center, dispersion and precision measures, and statistical tests for each experiment are denoted in the figure legends. Each assay was performed at least three times. All mass spectrometry data represent *n=3* biological replicates for each group. The between-group variances were similar, and the data were normally distributed. All analyses and graphs were generated with GraphPad Prism 10. A *p*-value of <0.05 was considered significant, precise *p*-values can be found in the figures.

### KEY RESOURCES TABLE

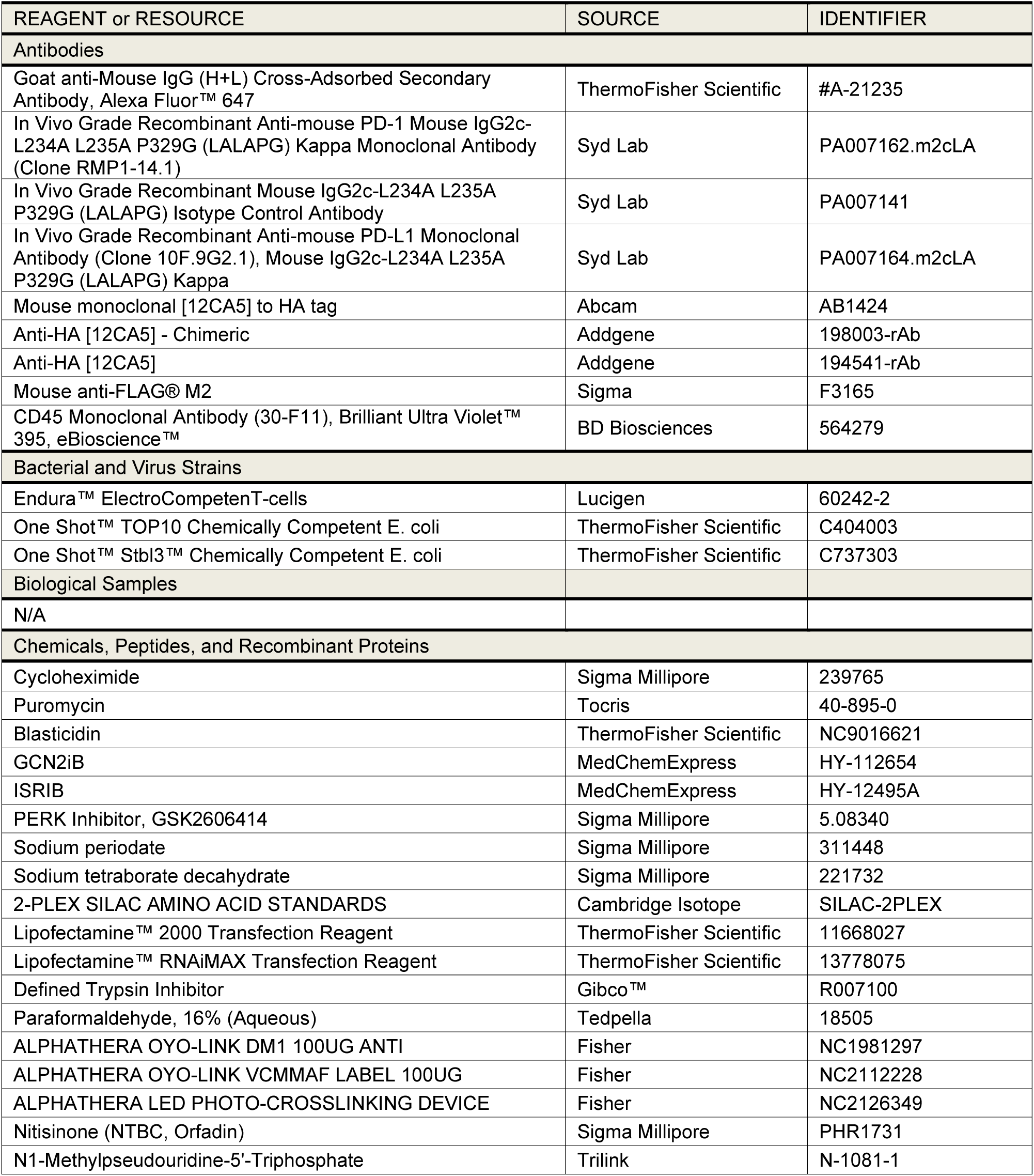
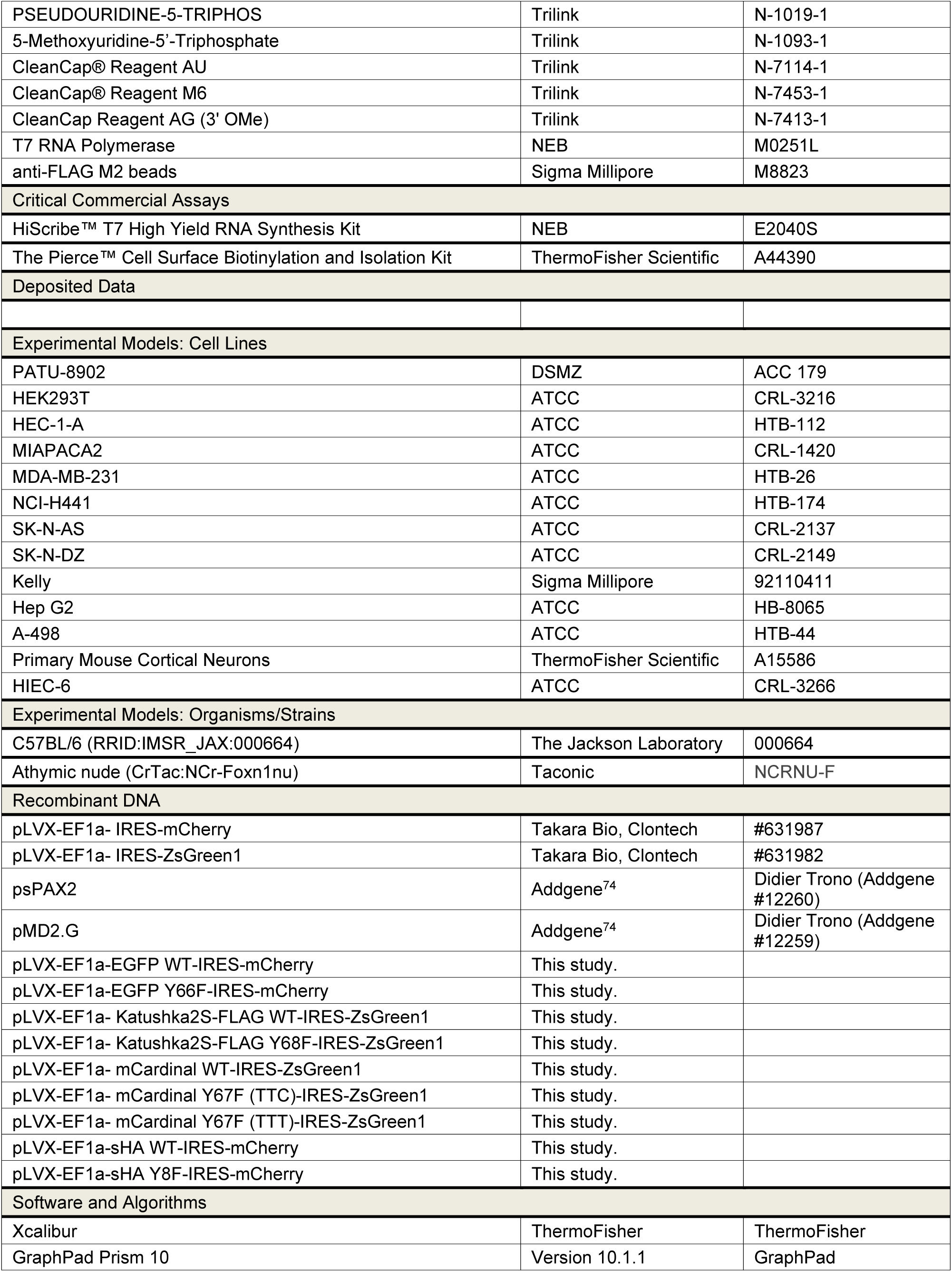
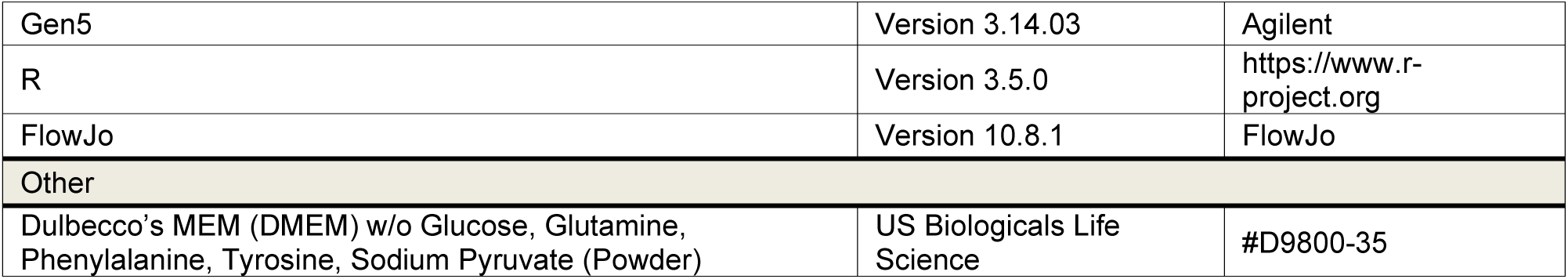

## Supplementary Table and Information

**Supplementary Table 1.** OMICS datasets. proteomics information.

## Supplementary Figures

**Figure S1.**
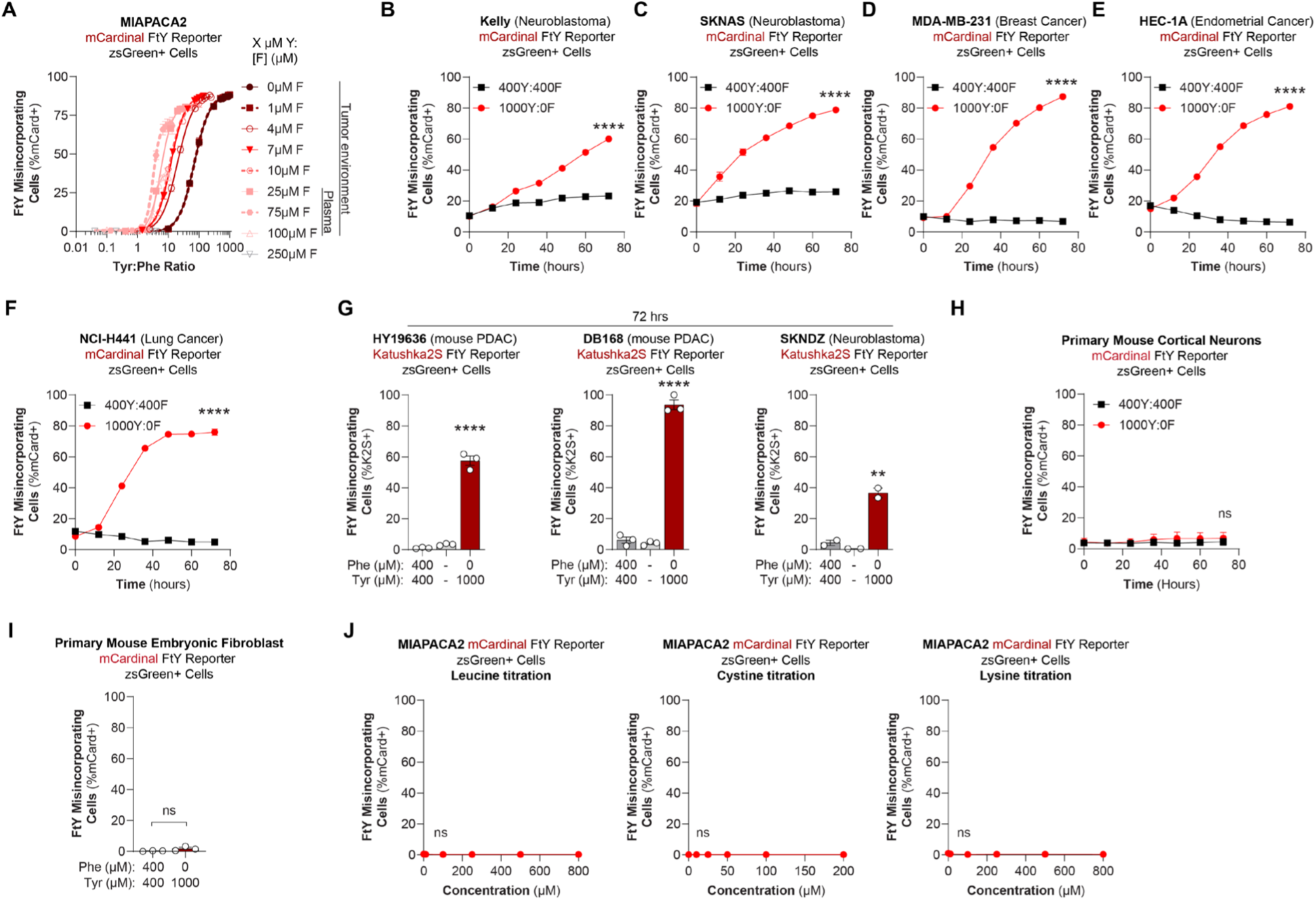
FtY misincorporation across different cancerous and non-cancerous cells and conditions. Related to Figure 1. **A**, Quantification of FtY misincorporating MIAPACA2 PDAC cells after 72 hours across the indicated Tyr:Phe ratios, plotted by individual Phe concentrations (from Figure 1H) (*n=3*). Phe range concentration physiologically similar to plasma and tumor microenvironment is highlighted on the right side of the graph. **B-F**, Time series of the percentage of FtY misincorporating Kelly (neuroblastoma, **B**), SKNAS (neuroblastoma, **C**), MDA-MB-231 (Breast Cancer cells, **D**), HEC-1A (Endometrial Cancer, **E**), or NCI-H441 (Lung Cancer, **F**) cells expressing mCardinal Y67F FtY reporter and grown in control (Y:F=400µM:400µM) and high Tyr conditions (Y:F=0µM:1000µM). mCardinal Y67F fluorescence was used as a marker to measure the percentage of FtY misincorporating cells (normalized to zsGreen) over time (*n=3*). **G,** Percentage of FtY misincorporating HY19636 and DB168 (mouse PDAC cells), and SKNDZ (Neuroblastoma) cells expressing Katushka2S Y68F. FtY misincorporating cells (normalized to zsGreen) have been quantified after 72h treatment in control (Y:F=400µM:400µM), depleted (Y:F=0µM:0µM) and high Tyr conditions (Y:F=0µM:1000µM) (*n=1-3*). **H,** Percentage of FtY misincorporating Primary Mouse Cortical Neurons expressing mCardinal Y67F FtY reporter and grown in control (Y:F=400µM:400µM) and high Tyr conditions (Y:F=0µM:1000µM). mCardinal Y67F fluorescence was used as a marker to measure the percentage of FtY misincorporating cells (normalized to zsGreen) over time (*n=3*). **I,** Percentage of FtY misincorporating Primary Mouse Embryonic Fibroblast expressing mCardinal Y67F FtY reporter and grown in control (Y:F=400µM:400µM) and high Tyr conditions (Y:F=0µM:1000µM). mCardinal Y67F fluorescence was used as a marker to measure the percentage of FtY misincorporating cells (normalized to zsGreen) over time (*n=3*). **J,** Quantification of the percentage of FtY misincorporating MIAPACA2 expressing mCardinal Y67F FtY reporter and grown in increasing concentration of Leucine (from 0µM to 800µM), Cystine (from 0µM to 200µM) and Lysine (from 0µM to 800µM). mCardinal Y67F fluorescence was used as a marker to measure the percentage of FtY misincorporating cells (normalized to zsGreen) upon each dosage (*n=3*). Where *“n”* represents the number of biologically independent replicates. Graphs (mean ± s.e.m.) were compared using two-way Student *t-test* (**I**), or one (**G**) or two (**B-F**, **H**, **J**)-way ANOVA, followed by Bonferroni post-hoc test (*\*\*p<0.01, ****p<0.0001*).

**Figure S2.**
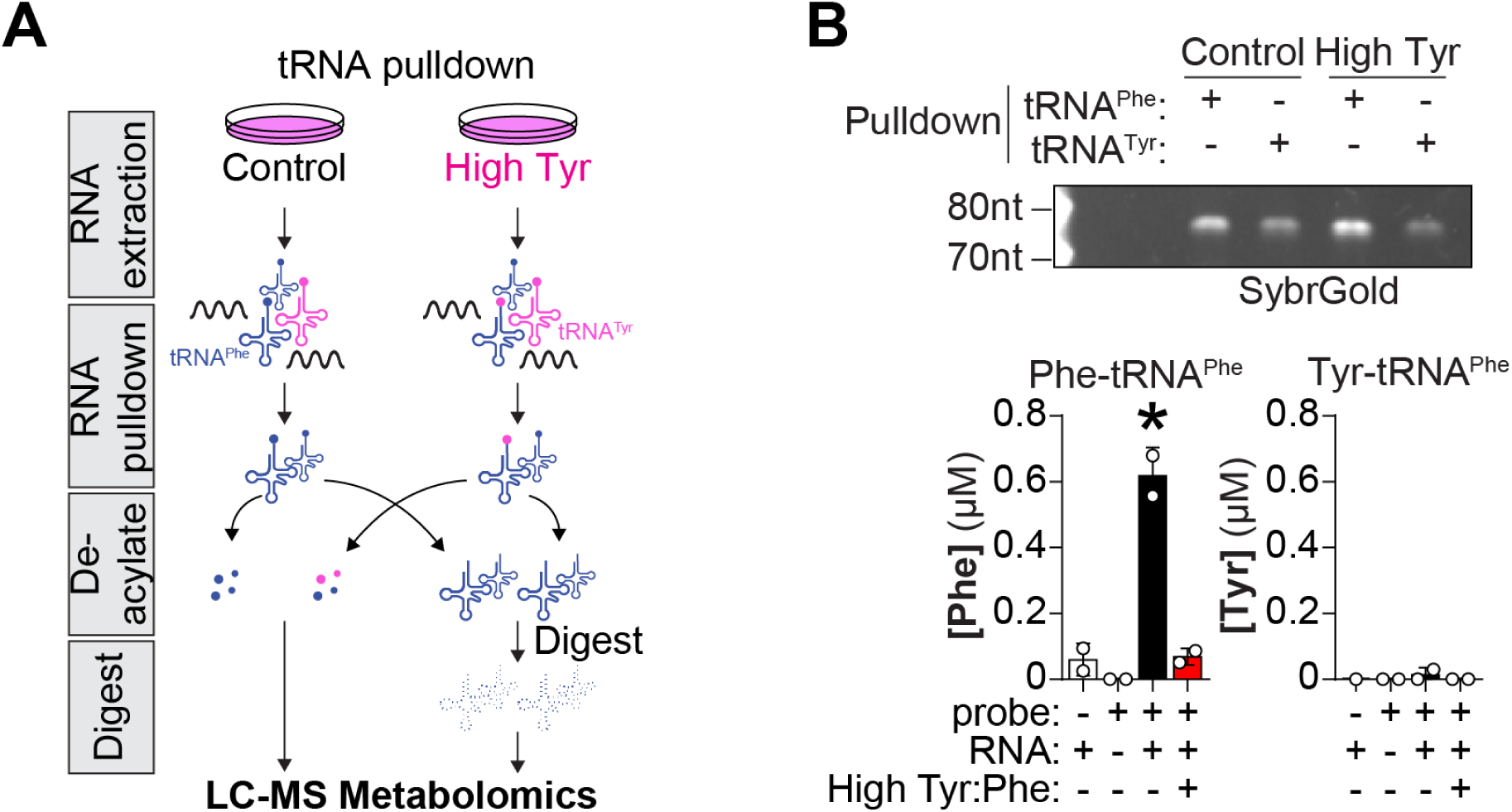
Determining the mechanism of FtY misincorporation in cancer cells. Related to Figure 2. **A**, Schematic illustrating the workflow for enriching tRNA^Phe^ or tRNA^Tyr^ to determine amino acid charging status by liquid chromatography–mass spectrometry (LC-MS). Cells were grown in control (Y:F=400µM:400µM) and high Tyr conditions (Y:F=0µM:1000µM). **B**, Nucleic acid gel of enriched tRNA^Phe^ and tRNA^Tyr^ in cancer cells grown in control (Y:F=400µM:400µM) or high Tyr conditions (Y:F=0µM:1000µM) for 72 hours. Phe and Tyr levels were measured from tRNA^Phe^ (*n=2*). Where “*n*” represents the number of biologically independent experiments for each group and condition. Graphs (mean ± s.e.m.) were compared using one-way ANOVA (**B**), followed by Bonferroni post-hoc test (*\*p<0.05*).

**Figure S3.**
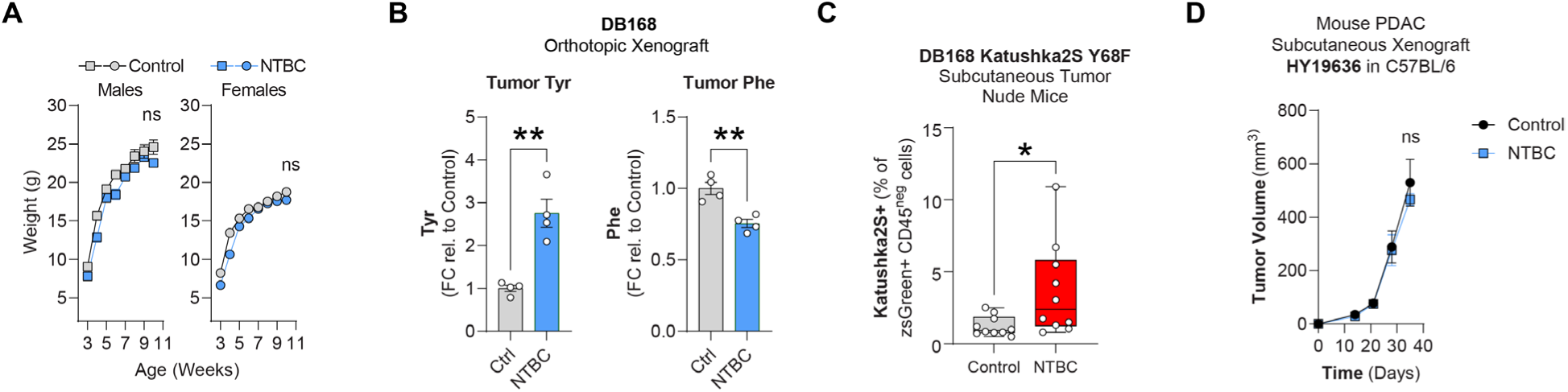
Increasing Tyr availability promotes FtY errors in PDAC tumors. Related to Figure 3. **A**, Weight measurement of C57BL/6 male and female mice treated with or without nitisinone (NTBC) (*n=5*). **B**, Tyr and Phe quantification (fold change, FC) of plasma metabolomic analysis from athymic nude mice DB168 orthotopic xenografts treated or not with NTBC (*n=4*). **C**, Flow cytometry analysis of DB168 expressing Katushka2S Y68F subcutaneous tumor from athymic nude mice treated or not with NTBC. Percentage of FtY misincorporating Katushka2S Y68F positive cells was normalized to zsGreen and calculated after excluding CD45^+^ cells (*n=10*). **D,** Tumor volume (mm^3^) measured over time in C57BL/6 mice subcutaneously injected with mouse PDAC cells (HY19636) treated or not with NTBC (n=10). Where “*n*” represents the number of biologically independent experiments for each group and condition. Graphs (mean ± s.e.m.) were compared using two-way Student *t-test* (**B**-**C**) or two-way ANOVA (**D**), followed by Bonferroni’s post-hoc test (*\*p<0.05, **p<0.01*).

**Figure S4.**
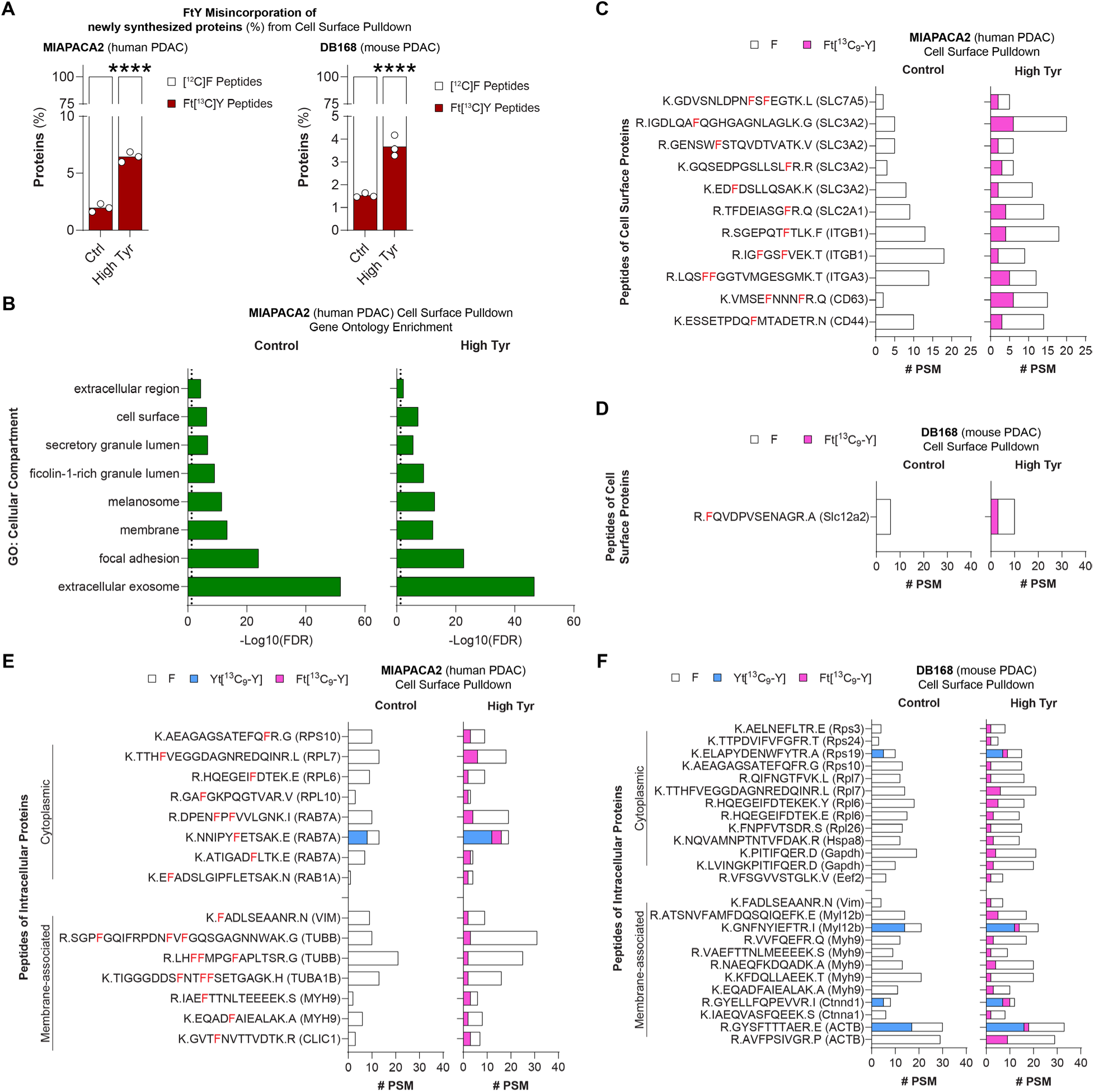
High Tyr:Phe imbalance can promote FtY errors on the cell surface proteome. Related to Figure 4. **A**, Proteomic analysis of the FtY misincorporation of newly synthesized proteins (%) of MIAPACA2 (human) and DB168 (mouse) PDAC cell surface pulldown in control (Ctrl) and high Tyr conditions (*n=3*). **B**, Gene Ontology (GO) enrichment analysis of cellular compartment for MIAPACA2 (human PDAC) Cell Surface Pulldown cultured in control (Y:F=400µM:400µM) and high Tyr conditions (Y:F=0µM:1000µM). The dotted line represents the *FDR = 0.05*. **C**, ^13^C_9_-labeling quantification of the cell surface proteomic analysis of MIAPACA2 cell surface pulldown. Control and high Tyr conditions were compared to identify the main mistranslating peptides. Mistranslating F residues for each peptide are highlighted in red. The plot represents the raw spectral count (# PSM). **D**, Representative peptides list of the cell surface proteomic analysis of DB168 mouse PDAC cells. Control and high Tyr conditions were compared to identify the main mistranslating peptides Ft[^13^C_9_-Y]. Mistranslating residues for each peptide are highlighted in red. The plot represents the spectral count (# PSM). **E**, Representative list of the cell surface proteomic analysis of cytoplasmic and membrane-associated peptides in MIAPACA2 human PDAC cells. Control and high Tyr conditions were compared to identify new synthesized proteins Yt[^13^C_9_-Y] and mistranslating peptides Ft[^13^C_9_-Y]. Mistranslating residues for each peptide are highlighted in red. The plot represents the spectral count (# PSM). **F**, Representative list of the cell surface proteomic analysis of cytoplasmic and membrane-associated peptides in DB168 mouse PDAC cells. Control and high Tyr conditions were compared to identify new synthesized proteins Yt[^13^C_9_-Y] and mistranslating peptides Ft[^13^C_9_-Y]. Mistranslating residues for each peptide are highlighted in red. The plot represents the spectral count (# PSM).

**Figure S5.**
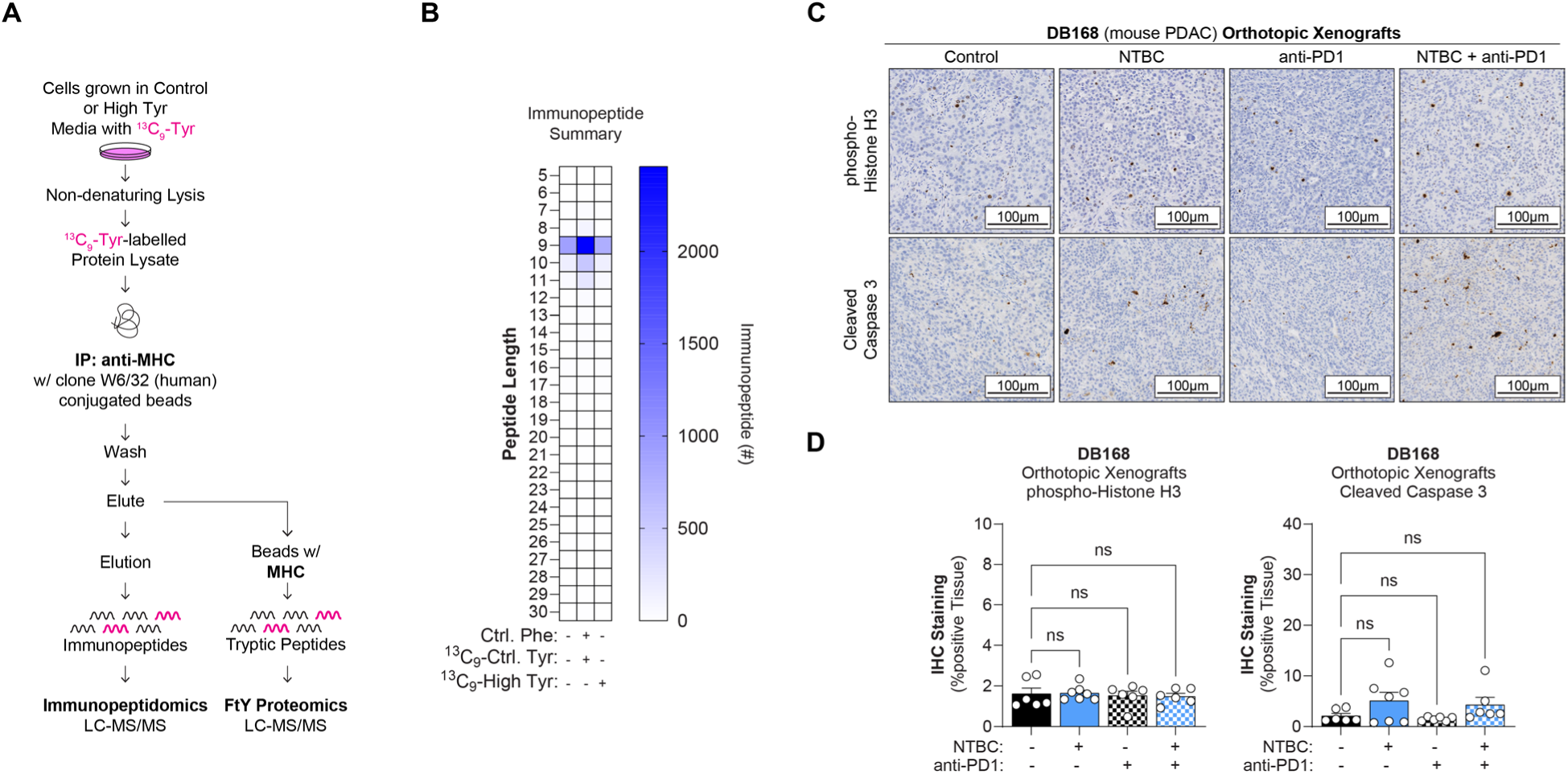
FtY increases neoantigens in cancers. Related to Figure 5. **A**, Illustration of the protocol for immunopurification of MHC-I and immunopeptide elution for liquid chromatography tandem mass spectrometry (LC-MS/MS) analysis. ^13^C_9_-Tyr labelled peptides are highlighted in pink. **B**, Heatmap representative of the immunopeptide length collected from the immunopeptidomics of cells grown in deprived (Y:F=0µM:0µM), control (Y:F=400µM:400µM) and high Tyr (Y:F=1000µM:0µM) conditions. **C**, Representative brightfield images of tumoral section from PDAC orthotopic xenograft DB168 C57BL/6 mice treated with or without NTBC, or anti-PD-1 (*n=6-7*). Immuno-Histochemistry assessment of phospho-histone H3 (marker for proliferating cells) and cleaved caspase 3 (marker for apoptotic cells). Scale-bar is 100µm. **D**, Quantification of brightfield images of tumoral section from PDAC orthotopic xenograft DB168 C57BL/6 mice treated with or without NTBC, or anti-PD-1 (data from C) (*n=6-7*). The following markers were quantified: phospho-histone H3 (marker for proliferating cells) and cleaved caspase 3 (marker for apoptotic cells). Where *“n”* is displayed as individual points and represent the number of biologically independent devices. Graphs (mean ± s.e.m.) were compared by one-way ANOVA (**D**), followed by Tukey’s post-hoc test.

**Figure S6.**
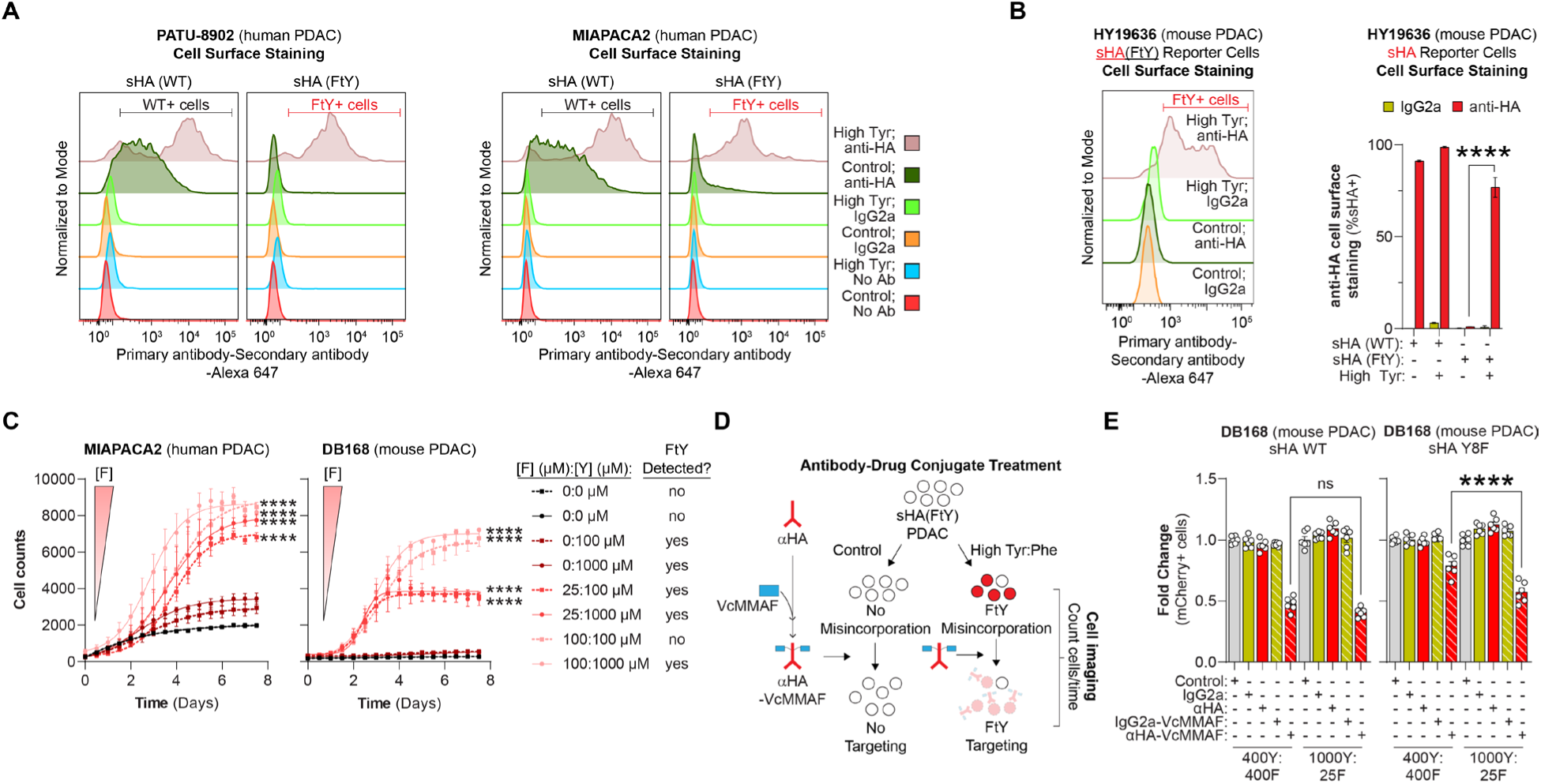
FtY errors on cell surface proteins can be targeted with biologics. Related to Figure 6. **A**, Representative flow plots of cell surface staining for sHA (WT) and sHA (FtY) in control and high Tyr conditions of PATU-8902 and MIAPACA2 (human PDAC). Alexa 647 was used as secondary antibody against anti-HA and IgG2a. **B**, Representative flow plots and relative % quantification of cell surface staining for sHA (WT) or sHA (FtY) in control (Y:F=400µM:400µM) and high Tyr conditions (Y:F=1000µM:0µM) of HY19636 (mouse PDAC). Alexa 647 was used as secondary antibody against anti-HA and IgG2a. **C**, Cell count curves of MIAPACA2 (human PDAC) and DB168 (mouse PDAC) upon different Phe:Tyr ratio over time. **D**, Schematic of the antibody-drug conjugate treatment to target misincorporating cells. Tubulin inhibitor, VcMMAF (valine-citrulline monomethyl auristatin F), is used to inhibit cell growth. **E**, Fold change quantification of the mCherry positive cells in control (F:Y=400µM:400µM) and high Tyr conditions (F:Y=25µM:1000µM) upon antibody-drug conjugate treatment (VcMMAF). DB168 (mouse PDAC) sHA WT and Y8F were compared (*n=3*). Where *“n”* represents the number of biologically independent experiments for each group and condition. Graphs represent mean ± s.e.m. and were compared using one (**B**) or two (**C, E**) -way ANOVA, followed by Tukey’s post-hoc test (*\*p<0.05, **p<0.01, ***p<0.005, ****p<0.0001*).

